# RNAProfile-Q: an RNA foundation model for post-transcriptional regulation

**DOI:** 10.64898/2026.12.09.772736

**Authors:** Ke Ding, Lixinyu Liu, Brian Parker, Jiayu Wen

**Affiliations:** John Curtin School of Medical Research, Australian National University, Canberra, Australia; The Shine-Dalgarno Centre for RNA Innovation, Australian National University, Canberra, Australia; ARC Centre of Excellence for the Mathematical Analysis of Cellular Systems, Canberra, Australia; School of Computing, Australian National University, Canberra, Australia; Biological Data Science Institute, Australian National University, Canberra, Australia

## Abstract

RNA function emerges from the interplay between sequence and cellular context, yet experimental measurements of post-transcriptional regulation remain largely modelled in isolation. Here we present RNAProfile-Q, an RNA foundation model in which a shared encoder reads the RNA sequence and each experiment is a composable query of biological and assay-specific factors that conditions only the decoders. RNAProfile-Q predicts protein binding, structure, modification, polyadenylation, splicing and translation at nucleotide resolution. Our model outperforms specialist models for polyadenylation and N^6^-methyladenosine modification while matching SpliceAI performance on splice-site prediction. Without variant-specific supervision, it ranks splice-disrupting variants across six genes (mean AUROC, 0.837 versus 0.530 before functional training), while retaining general-purpose RNA representations on BEACON. For withheld protein–cell combinations, the query composed for the correct cell predicts binding more accurately than the protein’s query from its other cell line. This query-based framework enables learning across diverse post-transcriptional assays and extends RNA regulatory predictions beyond observed experimental contexts.

## 1 Introduction

The fate of an RNA is shaped by multiple interacting layers of post-transcriptional regulation ^1^. An RNA may undergo splicing, cleavage, polyadenylation, chemical modification, folding and translation, while interacting with a diverse repertoire of RNA-binding proteins (RBPs) ^1–3^. Each layer is profiled by distinct assays. Enhanced crosslinking and immunoprecipitation (eCLIP) maps protein–RNA contacts ^4,5^, chemical probing reports nucleotide reactivity ^6^ and base-resolution methods quantify modifications such as N^6^-methyladenosine (m^6^A) and pseudouridine ^7–9^. Sequencing of 3*^′^* ends locates alternative polyadenylation (APA) sites ^10,11^, RNA sequencing quantifies splicing ^12,13^ and ribosome profiling (Ribo-seq) records translating ribosomes ^14^. Most experiments measure one layer in one cell type; ENCODE profiled 150 RBPs by eCLIP in only two cell lines ^15,16^. A model trained on these data must therefore represent which assay, protein and cell type each measurement came from, and predict the many combinations never measured.

RNA language models are pretrained on RNA sequences: RNA-FM, RiNALMo, RNAElectra and structRFM on non-coding RNAs ^17–22^, and others on pre-mRNA, untranslated regions or mature mRNA ^23–25^. Their embeddings transfer to structure and function tasks, including the BEACON benchmark ^17,18,26^. Pretraining uses sequence alone: the assay, RBP and cell enter only through a head fitted to each dataset. RNA language models generalise poorly to structural families absent from pretraining ^27^, and genomic language models often do no better than task-specific or one-hot supervised models ^28,29^. ATOM-1 ^30^ and PARNET ^31^ learn representations from measurements, but each from a single assay family, and PaRPI ^32^ classifies RBP binding sites with one model per cell line.

Supervised sequence-to-function models predict measurements, but only for the experiments they were trained on ^33,34^. Profile models such as BPNet ^35^ have been adapted to eCLIP ^31,36^, and specialist models predict splicing, polyadenylation, m^6^A deposition, mRNA half-life or translation efficiency ^37–43^. DNA-sequence models predict thousands of genomic tracks ^44–46^, and Borzoi, AlphaGenome and BigRNA include RNA-seq coverage and splicing ^45–47^. Each track owns its output parameters, so an experiment that was not performed has no output. Epigenomic imputation models predict unmeasured tracks from what is shared across cell types and assays ^48–52^, and DNACipher predicts variant effects for 38,582 cell type–assay combinations, including unmeasured ones ^53^.

Post-transcriptional regulation suits a model that keeps the experiment out of the encoder: its layers share sequence determinants and each experiment is defined by a few factors. The same RBPs recognise short motifs in structural contexts at splice sites, 3*^′^* ends and untranslated regions ^16,54–56^, and modifications act partly through reader proteins ^57^. In RNAProfile-Q, an encoder initialised from RNAElectra ^21^ reads the RNA sequence alone. Each experiment is a query that sums learned embeddings of its factors, such as RBP, cell type and assay, and conditions one of six decoders, one per layer ^58^. Composing the embeddings of trained factors gives a query for an experiment absent from training, and the encoder alone serves as an RNA language model.

RNAProfile-Q predicts all six layers on test chromosomes with one model. It outperforms the tested specialists for polyadenylation and m^6^A and matches SpliceAI on splice sites. The functional labels teach the encoder RNA processing: without variant labels it ranks splice-disrupting variants in six genes with an average area under the receiver operating characteristic curve (AUROC) of 0.837, compared with 0.530 for RNAElectra. The encoder remains a general RNA language model on the BEACON benchmark. Queries composed of trained factors predict the binding of RBP–cell combinations withheld from training, and the query composed for the correct cell predicts it more accurately than the trained query of the same RBP in its other cell line.

## 2 Results

### 2.1 A shared sequence encoder with six query-conditioned decoders

RNAProfile-Q separates the RNA sequence from the experiment that measured it (Fig. 1a). An encoder initialised from the RNA language model RNAElectra ^21^ reads the sequence alone. Each track (one output channel) has a query: the sum of learned embeddings of its experiment’s factors (RBP, cell or tissue, assay, condition, compartment, modification). The model has six modalities, one per layer, each with a decoder that the query conditions through feature-wise linear modulation (FiLM) ^58^. The decoders hold no per-track parameters, so any combination of trained factors is a valid query (Fig. 1b). Dual-balancing multi-task learning (DB-MTL) ^59^ balances the six modality losses and the replaced-token detection (RTD) loss ^60^, on windows of 600, 1,024 and 4,096 nt. Because the query enters only the decoders, the encoder exports as a stand-alone RNA language model.

**Fig. 1.**
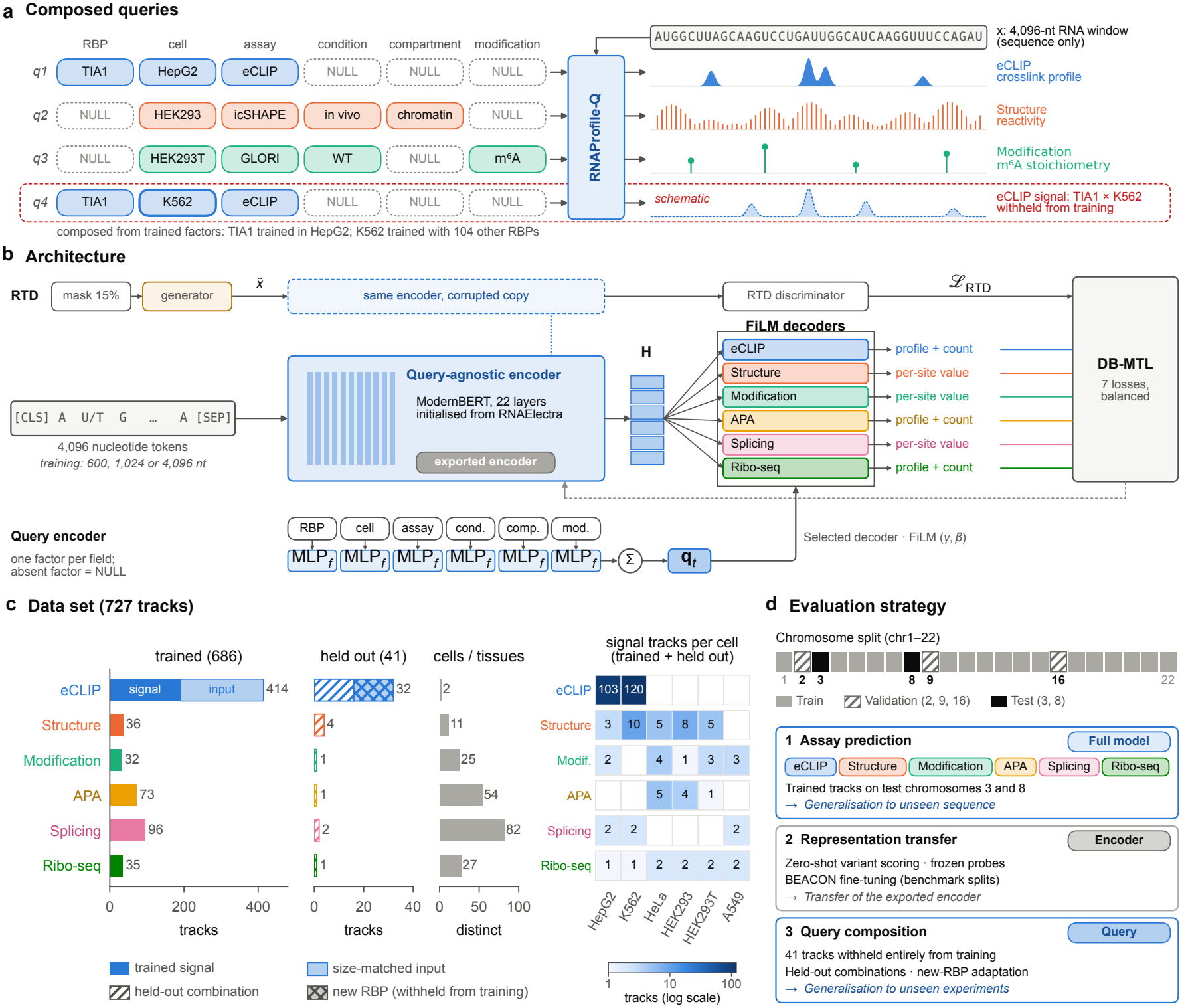
RNAProfile-Q separates the RNA sequence from the experiment that measures it. **a**, Six factors specify each experiment (NULL when not applicable). Queries q1–q3 are used for training; q4 combines trained factors into the held-out TIA1–K562 experiment. **b**, An encoder initialised from RNAElectra ^21^ yields per-nucleotide representations, read by six query-conditioned FiLM decoders. DB-MTL ^59^ balances the six modality losses and the RTD loss ^60^. **c**, 686 of 727 tracks trained (223 of them size-matched input controls), 41 held out. Heat strip, signal tracks per cell, trained and held out, for cells in three or more modalities. Grey bars, distinct cells or tissues per modality. **d**, Chromosome split and the three evaluations: assay prediction on test chromosomes, transfer of the exported encoder and query generalisation to held-out combinations and new RBPs.

The 727 tracks of the six modalities share one set of 4,096-nucleotide hg38 windows (Table 1, Fig. 1c). Of 166 cell and tissue labels, 23 recur across modalities and are trained by several layers. Test chromosomes 3 and 8 follow the PARNET eCLIP release ^61^. The harmonised 727-track dataset will be made publicly available upon publication.

**Table 1.**
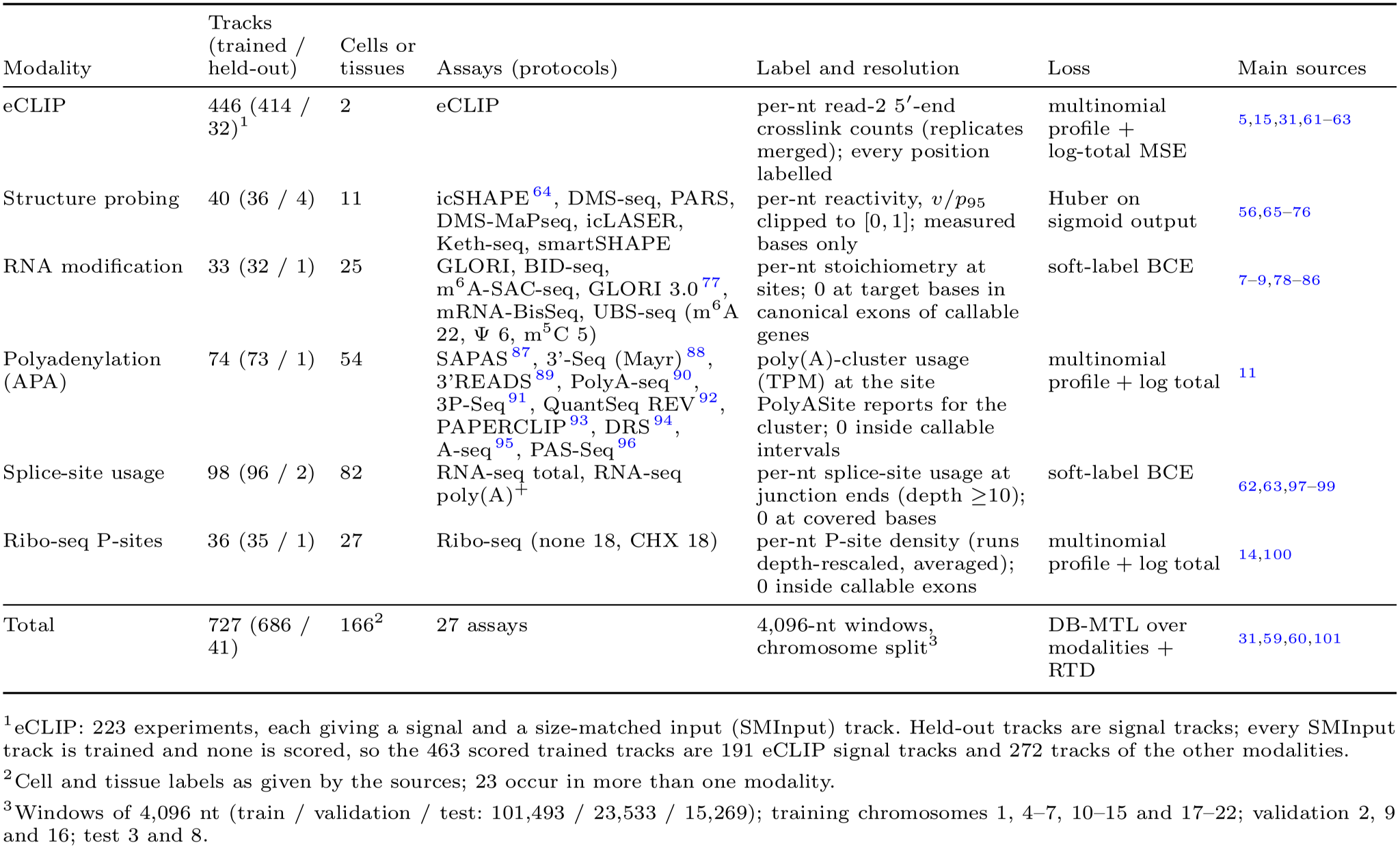
The dataset of RNAProfile-Q: 727 tracks in six modalities, 686 trained and 41 held out. One modality per layer of post-transcriptional regulation, all on one set of genomic windows.

| Modality | Tracks (trained / held-out) | Cells or tissues | Assays (protocols) | Label and resolution | Loss | Main sources |
|---|---|---|---|---|---|---|
| eCLIP | 446 (414 / 32)<sup>1</sup> | 2 | eCLIP | per-nt read-2 5′-end crosslink counts (replicates merged); every position labelled | multinomial profile + log-total MSE | <sup>5,15,31,61–63</sup> |
| Structure probing | 40 (36 / 4) | 11 | icSHAPE<sup>64</sup>, DMS-seq, PARS, DMS-MaPseq, icLASER, Keth-seq, smartSHAPE | per-nt reactivity, *v*/*p*<sub>95</sub> clipped to [0, 1]; measured bases only | Huber on sigmoid output | <sup>56,65–76</sup> |
| RNA modification | 33 (32 / 1) | 25 | GLORI, BID-seq, m<sup>6</sup>A-SAC-seq, GLORI 3.0<sup>77</sup>, mRNA-BisSeq, UBS-seq (m<sup>6</sup>A 22, Ψ 6, m<sup>5</sup>C 5) | per-nt stoichiometry at sites; 0 at target bases in canonical exons of callable genes | soft-label BCE | <sup>7–9,78–86</sup> |
| Polyadenylation (APA) | 74 (73 / 1) | 54 | SAPAS<sup>87</sup>, 3’-Seq (Mayr)<sup>88</sup>, 3’READS<sup>89</sup>, PolyA-seq<sup>90</sup>, 3P-Seq<sup>91</sup>, QuantSeq REV<sup>92</sup>, PAPERCLIP<sup>93</sup>, DRS<sup>94</sup>, A-seq<sup>95</sup>, PAS-Seq<sup>96</sup> | poly(A)-cluster usage (TPM) at the site PolyASite reports for the cluster; 0 inside callable intervals | multinomial profile + log total | <sup>11</sup> |
| Splice-site usage | 98 (96 / 2) | 82 | RNA-seq total, RNA-seq poly(A)<sup>+</sup> | per-nt splice-site usage at junction ends (depth ≥10); 0 at covered bases | soft-label BCE | <sup>62,63,97–99</sup> |
| Ribo-seq P-sites | 36 (35 / 1) | 27 | Ribo-seq (none 18, CHX 18) | per-nt P-site density (runs depth-rescaled, averaged); 0 inside callable exons | multinomial profile + log total | <sup>14,100</sup> |
| Total | 727 (686 / 41) | 166<sup>2</sup> | 27 assays | 4,096-nt windows, chromosome split<sup>3</sup> | DB-MTL over modalities + RTD | <sup>31,59,60,101</sup> |

<sup>1</sup>eCLIP: 223 experiments, each giving a signal and a size-matched input (SMInput) track. Held-out tracks are signal tracks; every SMInput track is trained and none is scored, so the 463 scored trained tracks are 191 eCLIP signal tracks and 272 tracks of the other modalities.
<sup>2</sup>Cell and tissue labels as given by the sources; 23 occur in more than one modality.
<sup>3</sup>Windows of 4,096 nt (train / validation / test: 101,493 / 23,533 / 15,269); training chromosomes 1, 4–7, 10–15 and 17–22; validation 2, 9 and 16; test 3 and 8.

Forty-one tracks are withheld from training (Supplementary Table 1): 16 held-out RBP–cell combinations, 9 tracks of the other modalities and 16 tracks of eight new RBPs, whose mean crosslink-profile Pearson *r* (profile *r*) defines the untrained-RBP level.

Each claim has its own test set (Fig. 1d). First, the whole model is scored on the trained tracks of the test chromosomes and compared with published specialists. Second, the encoder alone is tested by zero-shot variant scoring, by frozen probes (small models on its fixed embeddings) and by fine-tuning on BEACON ^26^, and origin controls (label-free continued pretraining, single-modality encoders, random initialisation) trace its knowledge. Third, the query is tested on the 41 held-out tracks against trained tracks and the untrained-RBP level.

### 2.2 One model predicts all six layers of regulation

On the trained tracks of test chromosomes 3 and 8, RNAProfile-Q predicts where RBPs crosslink, how bases react to chemical probes and where modified bases lie (Fig. 2a,c).

**Fig. 2.**
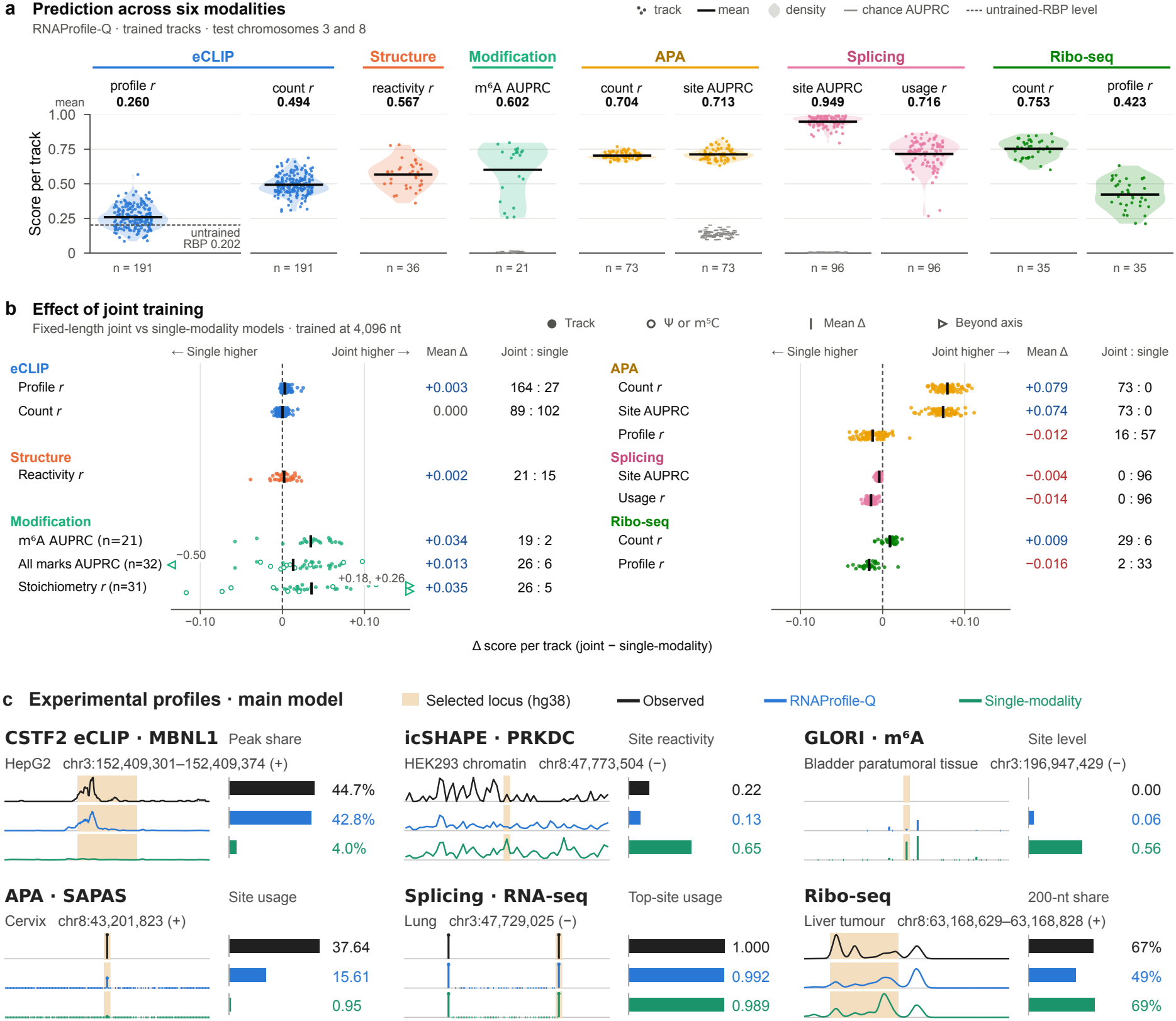
One model predicts all six layers, and joint training improves APA and m^6^A prediction. **a**, Accuracy of RNAProfile-Q per trained track on test chromosomes 3 and 8. Points, tracks, with *n* under each axis; black line and number, mean; shading, density. Grey dashes, chance AUPRC. Dashed line, the untrained-RBP level: mean profile *r* of the 16 tracks of new RBPs. **b**, Joint and single-modality models trained on 4,096-nt windows. Each point gives the score difference for one track; positive values favour joint training. **c**, One example locus per modality: measured profiles (black), RNAProfile-Q predictions (blue) and single-modality predictions (green), in RNA 5*^′^*-to-3*^′^* order. Bars quantify the shaded site or interval.

Its crosslink profiles reached a mean profile *r* of 0.260 over 191 trained eCLIP signal tracks, above the untrained-RBP level of 0.202, and its reactivity *r* was 0.567 over 36 structure-probing tracks. It detected m^6^A sites in 21 tracks at 92 times chance on average (area under the precision–recall curve, AUPRC, 0.602) and pseudouridine and 5-methylcytosine (m^5^C) sites at 22 times chance (AUPRC 0.191; 11 tracks).

The same model predicts how transcripts are processed and translated. It predicted poly(A)-site usage totals in 73 APA tracks at a count *r* (correlation of predicted and observed log totals per tile) of 0.704 and footprint totals in 35 Ribo-seq tracks at 0.753, and it located splice sites in 96 RNA-seq tracks with an AUPRC of 0.949. These trained-track results are reproduced on validation chromosomes 2 and 16 (Supplementary Table 2).

### 2.3 Joint training improves polyadenylation and m^6^A prediction

Trained jointly on 4,096-nt windows, a model of the same architecture (the fixed-length model; Methods) predicts polyadenylation and m^6^A better than single-modality models trained with the same initialisation, schedule and windows (Fig. 2b). Joint training raised APA count *r* from 0.640 to 0.719 on all 73 tracks and m^6^A AUPRC from 0.552 to 0.586 on 19 of 21 tracks. Because the two models differ only in the labels of the other five layers, both layers gain from that supervision. The gains recurred on validation chromosomes 2 and 16 (APA count *r* +0.071, higher on all 73 tracks; m^6^A AUPRC +0.035, higher on 18 of 21; Supplementary Table 2). Joint training left the eCLIP and structure metrics within 0.01 and cost a little on splice-site usage and on the profile shape of APA and Ribo-seq (Supplementary Table 3).

### 2.4 One model outperforms APA and m^6^A specialists

On the same tiles and labels (Methods), RNAProfile-Q outperforms the tested specialists for polyadenylation and m^6^A (Fig. 3a,b,d). It matches SpliceAI ^37^ on splice sites, with an AUPRC of 0.949 versus 0.953 (Fig. 3d). The margins hold with a cell-agnostic query (Supplementary Table 4).

**Fig. 3.**
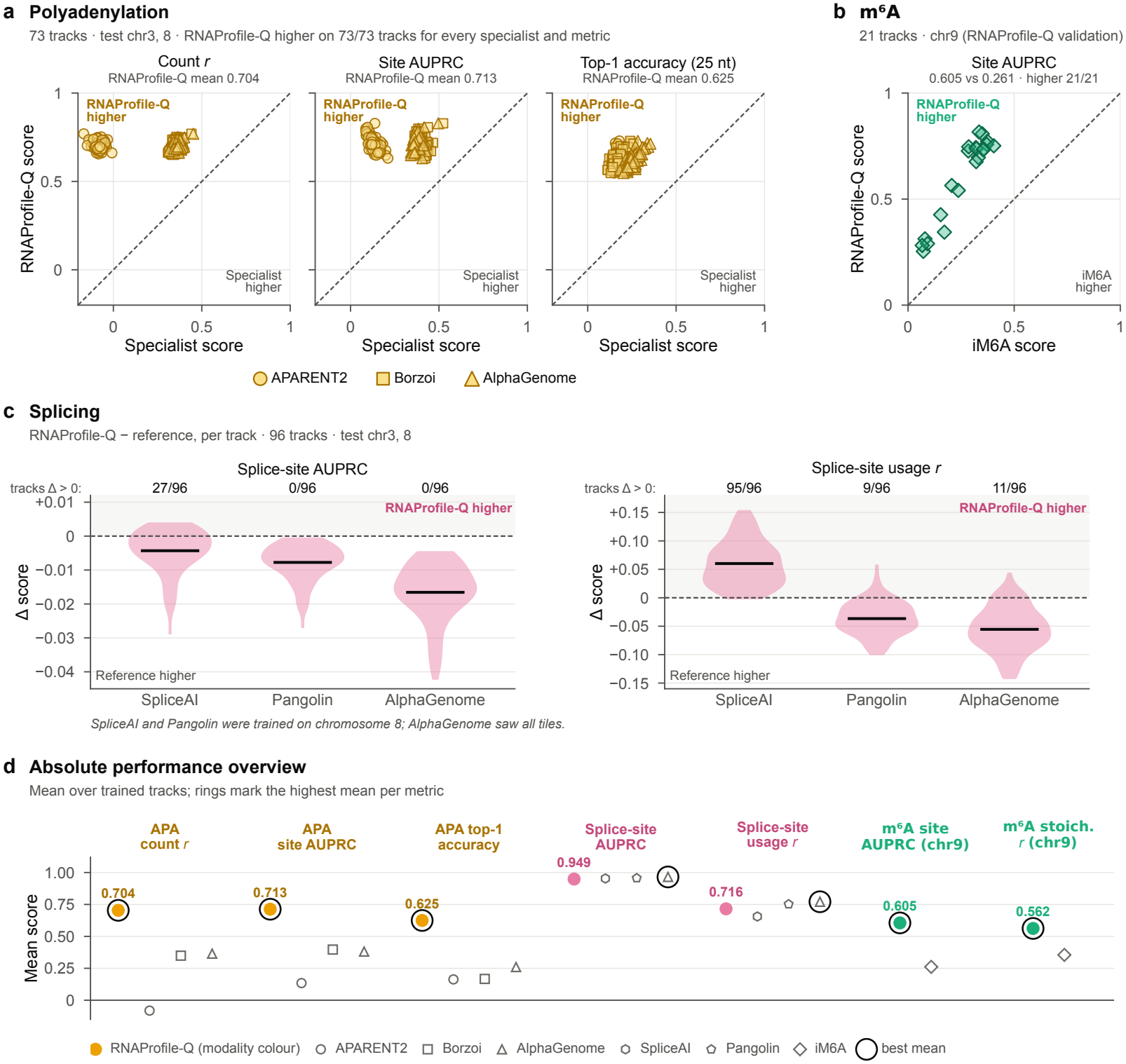
RNAProfile-Q outperforms APA and m^6^A specialists on every track and matches SpliceAI on splice sites. Test chromosomes 3 and 8 unless stated. Dashed lines, equal scores. **a**, APA, 73 tracks, against APARENT2 ^40^, Borzoi ^45^ and AlphaGenome ^46^. **b**, m^6^A, 21 tracks, on chromosome 9, which iM6A ^41^ did not see in training. **c**, Per-track differences, RNAProfile-Q minus specialist, 96 splicing tracks, against SpliceAI ^37^, Pangolin ^38^ and AlphaGenome. Violins, density of the differences; bars, means; counts, tracks where RNAProfile-Q scores higher. **d**, Track means of RNAProfile-Q, filled, and of the specialists, open, for the metrics of a–c and m^6^A stoichiometry *r* (chromosome 9). Ring, best mean per metric.

For polyadenylation, RNAProfile-Q predicted poly(A)-site usage totals at count *r* 0.704, compared with 0.365 for AlphaGenome ^46^ and 0.349 for Borzoi ^45^ (Fig. 3a,d). It was higher than these two models and APARENT2 ^40^ on all 73 tracks for every metric.

For m^6^A, RNAProfile-Q more than doubled the mean AUPRC of iM6A ^41^, 0.605 versus 0.261, and was higher on all 21 tracks of chromosome 9 (Fig. 3b).

For splicing, RNAProfile-Q exceeded SpliceAI on splice-site usage (*r* 0.716 versus 0.655, higher on 95 of 96 tracks; Fig. 3c,d). Pangolin ^38^ and AlphaGenome lead on both splicing metrics (splice-site AUPRC 0.957 and 0.965, splice-site usage *r* 0.752 and 0.771; Supplementary Table 4).

### 2.5 Functional training teaches the encoder RNA processing

Without any variant label, the frozen encoder of RNAProfile-Q ranks splice-disrupting variants and marks splice sites. In zero-shot variant scoring, the cosine distance between the frozen embeddings of the reference and the alternative sequence scores each variant (Methods). On SpliceBench ^102,103^, variant sets for six genes with 1,060 splice-disrupting variants among 3,912, RNAProfile-Q reached a six-gene average AUROC of 0.837 (95% bootstrap interval 0.819 to 0.854; Supplementary Table 5); RNAElectra ^21^ reached 0.530 and RiNALMo-giga ^18^, the best other encoder, 0.606.

RNAProfile-Q also exceeded a score built from the distance to the nearest annotated splice site (0.781; Table 2; Fig. 4b; Supplementary Table 6), by 0.055 (paired 95% bootstrap interval 0.031 to 0.080; Supplementary Table 5). On the six-gene average AUROC it matched Pangolin ^38^ (0.835) and was below SpliceAI ^37^ (0.858) and AlphaGenome ^46^ (0.883; Fig. 4b).

**Fig. 4.**
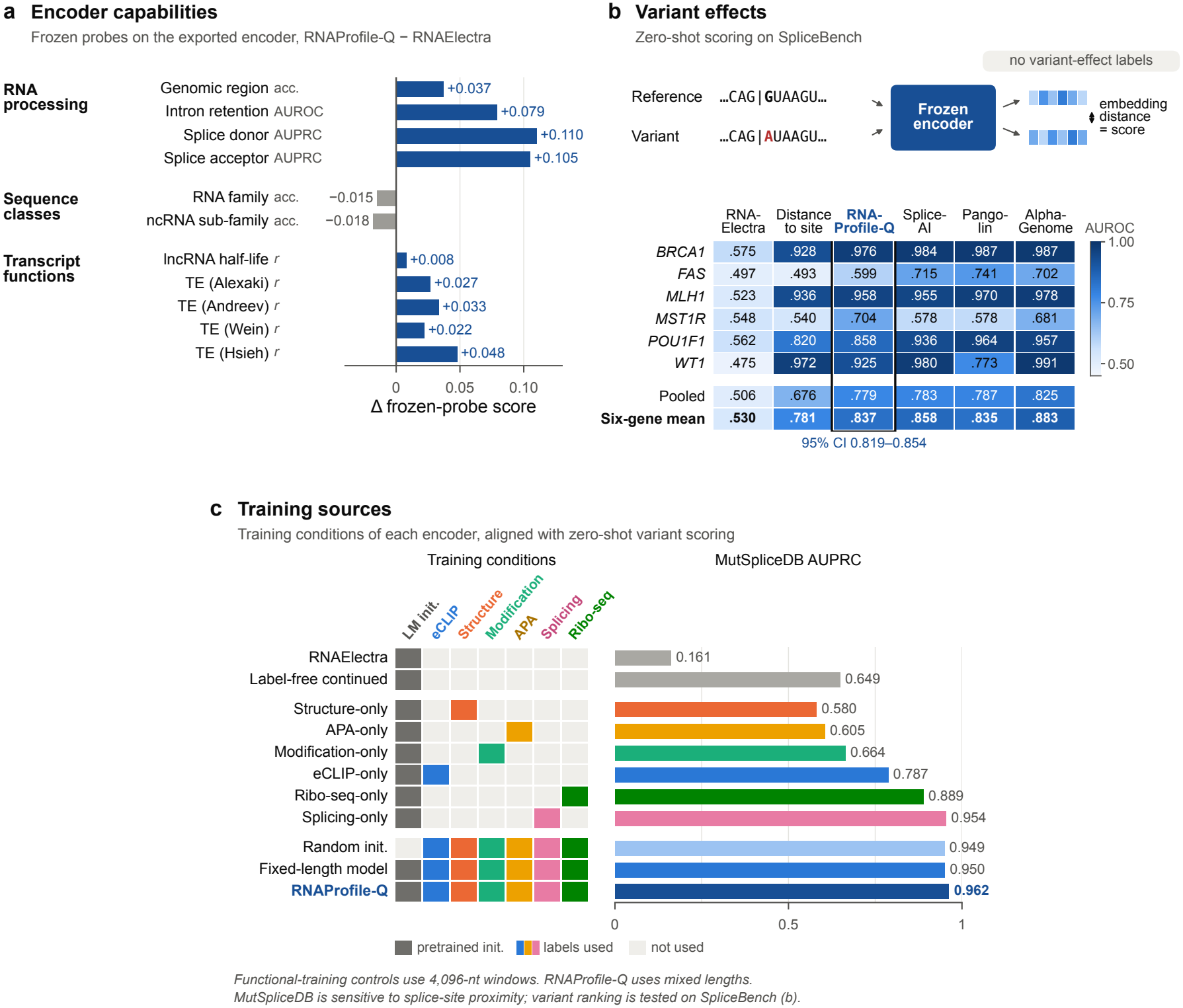
Functional supervision builds transferable representations of RNA processing. **a**, RNAProfile-Q minus RNAElectra ^21^ per frozen probe; grey where negative; values in Table 2. TE, translation efficiency ^104–107^. **b**, Zero-shot variant scoring on SpliceBench ^102,103^. Heat map, AUROC per gene ^102,108–112^, pooled and as the six-gene average, for RNAElectra, distance to the nearest annotated splice site alone (Supplementary Table 6), RNAProfile-Q, SpliceAI ^37^, Pangolin ^38^ and AlphaGenome ^46^; below, 95% bootstrap interval of the six-gene average of RNAProfile-Q (Supplementary Table 5). **c**, Origin of the capability. Left, training conditions of each encoder. Right, zero-shot MutSpliceDB ^113^ AUPRC (Supplementary Table 7). Controls were trained on 4,096-nt windows, RNAProfile-Q on mixed lengths.

**Table 2.** Among the eight RNA encoders measured here, the frozen encoder of RNAProfile-Q has the highest zero-shot score on every splice-variant read-out. Frozen probes and zero-shot variant scoring of RNAProfile-Q and seven other RNA models, with identical datasets, splits and folds for every encoder. Bold: best value in the row; TE: translation efficiency.

| Read-out | Metric | RNAProfile-Q | RNAElectra | RNA-FM | RiNALMo-giga | RiNALMo-mega | Orthrus | Orthrus-NM | structRFM |
|---|---|---|---|---|---|---|---|---|---|
| *RNA-processing read-outs, frozen probes* |  |  |  |  |  |  |  |  |  |
| Genomic region | acc. | **0.944** | 0.907 | 0.902 | 0.931 | 0.930 | 0.921 | 0.791 | 0.887 |
| Intron retention | AUROC | **0.886** | 0.807 | 0.784 | 0.823 | 0.812 | 0.782 | 0.684 | 0.796 |
| Splice site, donor | AUPRC | **0.939** | 0.829 | 0.908 | 0.906 | 0.864 | 0.762 | 0.363 | 0.917 |
| Splice site, acceptor | AUPRC | 0.938 | 0.833 | 0.934 | 0.906 | 0.867 | 0.755 | 0.374 | **0.945** |
| *RNA-processing read-outs, zero-shot variant scoring*<sup>a</sup> |  |  |  |  |  |  |  |  |  |
| MutSpliceDB | AUROC | **0.990** | 0.542 | 0.571 | 0.795 | 0.575 | 0.500 | 0.500 | 0.615 |
| MutSpliceDB | AUPRC | **0.962** | 0.161 | 0.179 | 0.463 | 0.174 | 0.139 | 0.149 | 0.198 |
| SpliceBench (pooled) | AUROC | **0.779** | 0.506 | 0.655 | 0.565 | 0.462 | 0.541 | 0.510 | 0.500 |
| SpliceBench (pooled) | AUPRC | **0.686** | 0.267 | 0.401 | 0.369 | 0.245 | 0.291 | 0.276 | 0.277 |
| SpliceBench (six-gene average) | AUROC | **0.837** | 0.530 | 0.524 | 0.606 | 0.514 | 0.532 | 0.521 | 0.560 |
| SpliceBench (six-gene average) | AUPRC | **0.782** | 0.377 | 0.389 | 0.478 | 0.378 | 0.381 | 0.380 | 0.410 |
| *Sequence-class read-outs, frozen probes* |  |  |  |  |  |  |  |  |  |
| RNA family | acc. | 0.922 | 0.937 | 0.905 | **0.945** | 0.939 | 0.932 | 0.671 | 0.896 |
| ncRNA sub-family | acc. | 0.961 | 0.979 | **0.985** | 0.980 | 0.976 | 0.948 | 0.870 | 0.984 |
| *Transcript-level regressions, frozen probes* |  |  |  |  |  |  |  |  |  |
| lncRNA half-life | *r* | 0.562 | 0.554 | 0.551 | 0.539 | 0.558 | **0.577** | 0.440 | 0.512 |
| TE, Alexaki (HEK293T) | *r* | 0.463 | 0.436 | 0.414 | 0.444 | 0.446 | **0.490** | 0.287 | 0.368 |
| TE, Andreev (HEK293T) | *r* | 0.329 | 0.296 | 0.243 | **0.334** | 0.321 | 0.326 | 0.061 | 0.266 |
| TE, Wein (muscle) | *r* | 0.289 | 0.267 | **0.290** | 0.277 | 0.261 | 0.255 | 0.021 | 0.201 |
| TE, Hsieh (PC3) | *r* | 0.458 | 0.410 | 0.406 | **0.474** | 0.455 | 0.450 | 0.263 | 0.424 |

Baselines use their released weights. Classification read-outs: test accuracy. lncRNA half-life and TE: Pearson *r* of out-of-fold predictions; TE with gene-grouped folds. Splice site: AUPRC of the probe applied at every position of the window and averaged. MutSpliceDB and SpliceBench: AUROC and AUPRC of the zero-shot score (Methods), without variant labels; SpliceBench pooled over all variants and as the six-gene average (unweighted mean of the per-gene values). Sequences longer than an encoder’s longest training or maximum input are embedded in consecutive chunks of that length (RNAProfile-Q 4,096 nt, RNAElectra 1,024 nt). <sup>a</sup>Distance to the nearest annotated splice site alone: MutSpliceDB AUROC 0.994, AUPRC 0.960; pooled SpliceBench 0.676, 0.579; six-gene average 0.781, 0.723 (Supplementary Table 6).

MutSpliceDB ^113^ has 2,898 variants: 425 positives, which lie at splice sites (411 within 2 nt), and 2,473 gnomAD negatives (89 within 2 nt). RNAProfile-Q reached an AUROC of 0.990 and an AUPRC of 0.962 from sequence alone; RNAElectra reached 0.542 and 0.161, and RiNALMo-giga an AUPRC of 0.463 (Table 2; AUPRC in Fig. 4c). Distance to the nearest annotated splice site alone reaches 0.994 and 0.960 (Supplementary Table 6); among the 500 variants within 2 nt of a splice site, the score was above distance on AUPRC (0.984 versus 0.969; Supplementary Table 5). On the same data, PARNET ^31^ reports a MutSpliceDB AUROC of 0.974 and a six-gene SpliceBench AUROC of 0.777 (the mean of its six reported per-gene values).

The 11 frozen-probe read-outs of Fig. 4a show the same shift towards RNA processing. RNAProfile-Q was the best of the eight measured encoders on nine of the ten RNA-processing read-outs of Table 2, among them splice donors, intron retention and genomic region; on splice acceptors, structRFM was ahead (0.945 versus 0.938). Across all 17 read-outs, RNAProfile-Q was more than 0.01 above RNAElectra on 14. On RNA family and ncRNA sub-family classification it was below RNAElectra (0.922 versus 0.937 and 0.961 versus 0.979). RNAProfile-Q was above RNAElectra on all four translation-efficiency sets and within 0.02 of the best encoder on three.

The capability comes from the functional labels. Each control changes one design choice of a model trained from RNAElectra weights on 4,096-nt windows, the fixed-length model (Fig. 4c; Supplementary Table 7). Trained from random weights, the encoder still learns to locate splice sites: it reached a MutSpliceDB AUPRC of 0.949, versus 0.950 for the fixed-length model. Label-free continued pretraining (replaced-token detection on the same windows) raised MutSpliceDB AUPRC from 0.161 for RNAElectra to 0.649, far below 0.950 with the labels. Splicing and ribosome-footprint labels are the main sources: the splicing-only encoder reached 0.954 and the Ribo-seq-only encoder 0.889. The eCLIP-only encoder reached an intermediate 0.787, and the structure-, modification- and APA-only encoders stayed near label-free continued pretraining (0.580 to 0.664).

### 2.6 The encoder remains a general RNA language model

Fine-tuned on 12 BEACON tasks ^26^ in three categories, RNAProfile-Q retains the general-purpose performance of RNAElectra, with its largest gain on splice-site prediction, and its 12-task mean is above that of every RNA language model evaluated in the BEACON paper (Fig. 5a). On mRNABench ^114^, which scores linear probes on frozen embeddings, RNAProfile-Q ranks above every RNA language model that is not specialised for mRNA and above RNAElectra, its starting point (Fig. 5b). The models ranked higher are mRNA-specific models, pretrained only on mRNA and given coding-sequence and splice-site tracks as input ^25^, a CNN trained on each task with those tracks, and genome language models several times its size ^115–117^.

**Fig. 5.**
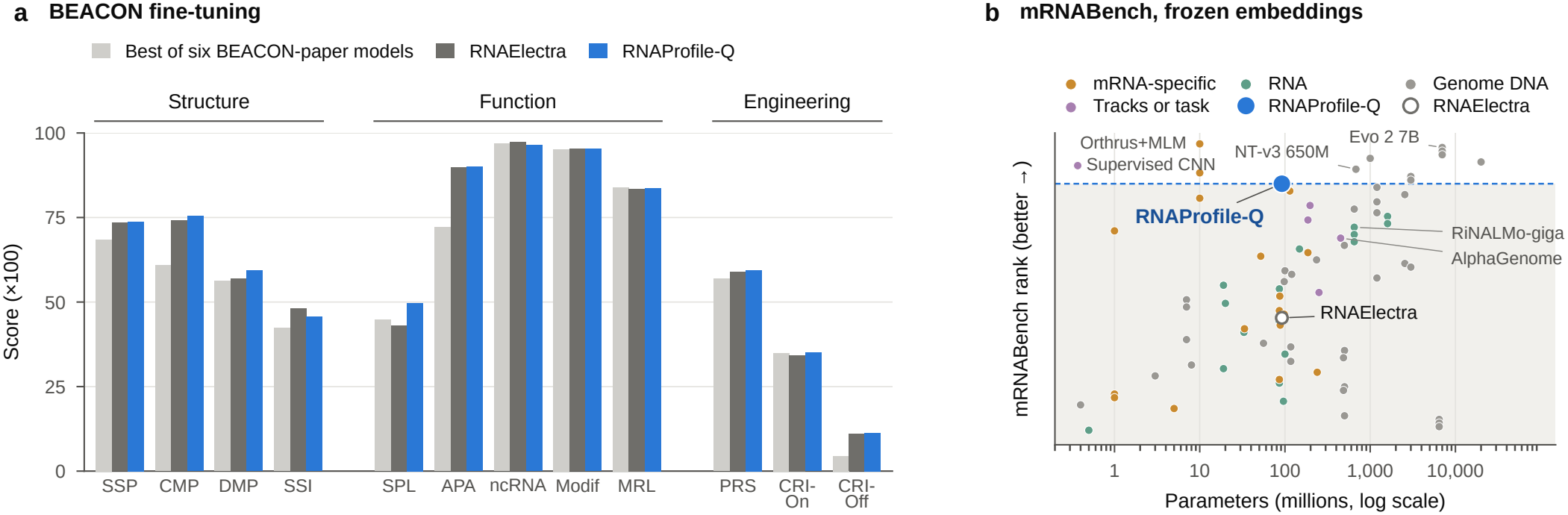
The encoder of RNAProfile-Q remains a general-purpose RNA language model. **a**, BEACON ^26^, 12 tasks in three categories, after fine-tuning: RNAProfile-Q, RNAElectra ^21^ as reported in its preprint, and per task the best of six RNA language models of the BEACON paper, each in its variant with the highest 12-task mean. **b**, mRNABench ^114^, linear probes on frozen embeddings: leaderboard rank of each model against its published parameter count (log scale); colours, model class. Highlighted, RNAProfile-Q; horizontal line, its rank; open circle, RNAElectra.

### 2.7 Composed queries predict withheld RBP–cell combinations

Composed queries predict RBP binding in combinations withheld from training, and the query of the correct cell predicts it best. In the 16 held-out combinations, the RBP and the cell line were each trained, but not together. On test chromosomes 3 and 8, the query composed for the correct cell reached a mean profile *r* of 0.234 and a mean count *r* of 0.425, compared with 0.227 and 0.329 for the trained query of the same RBP in its other cell line (Fig. 6b,d; Supplementary Table 8). The 191 trained eCLIP tracks reached a mean profile *r* of 0.260 (Fig. 6b; Supplementary Table 2). On validation chromosomes 2 and 16 the held-out combinations reached 0.247 and the trained tracks 0.272 (Supplementary Table 2).

**Fig. 6.**
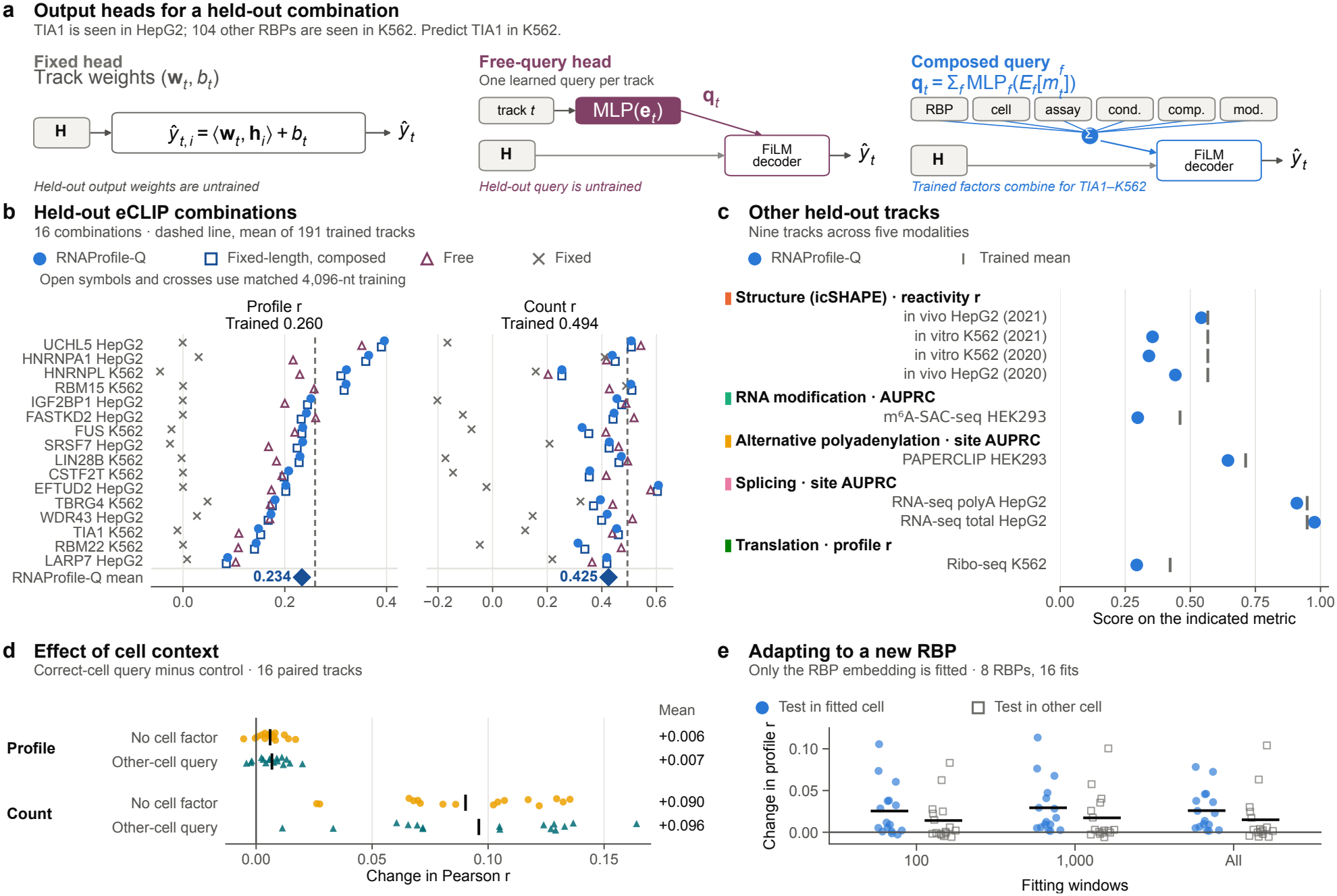
Composed queries predict withheld RBP–cell combinations, and the query of the correct cell predicts them best. Test chromosomes 3 and 8. **a**, Per-track fixed and free-query heads and the composed query of experimental factors. **b**, Profile *r* and count *r* of the 16 held-out eCLIP combinations. Dashed lines, trained-track means; open symbols and crosses, models trained on 4,096-nt windows. **c**, Nine held-out tracks of five other modalities; grey ticks, trained-track means. **d**, Correct cell query minus the query without cell factor (circles) or the other cell’s query of the same RBP (triangles). **e**, Change in profile *r* after fitting only a new RBP’s embedding on increasing numbers of windows, in the fitted (filled) or other cell (open).

Against the observed enrichment over the paired input control in 1-kb bins, composed queries reached *r* 0.450, compared with 0.275 for the median query of the other RBPs of the same cell line, and were above it on 12 of 16 combinations (two-sided Wilcoxon signed-rank ^118^ *P* = 0.025; Methods). On trained tracks the two values were 0.626 and 0.288.

Per-track heads, as used by RBPNet and PARNET ^31,36^, learn output weights (fixed head) or a query vector without factors (free-query head) for each track, so they have no trained output for a held-out track (Fig. 6a). Trained on 4,096-nt windows, a fixed head reached profile *r* 0.000 on the held-out combinations and a free-query head 0.195, about the untrained-RBP level of the fixed-length model (0.200). The composed query of the fixed-length model reached 0.229 and was higher than the free-query head on 13 of 16 tracks (Wilcoxon *P* = 0.0027; Supplementary Table 9).

Composed queries also predict the held-out tracks of the other five modalities (Fig. 6c). For four of these nine tracks (m^6^A-SAC-seq in HEK293, both splicing tracks in HepG2 and Ribo-seq in K562), the cell factor was trained only on other modalities. On four held-out icSHAPE tracks, reactivity *r* was 0.420. For the held-out m^6^A-SAC-seq ^8^–HEK293 combination, AUPRC on chromosome 9 was 0.298, compared with 0.091 for iM6A ^41^. The held-out APA track reached count *r* 0.678 (trained mean 0.704), the two held-out splicing tracks splice-site AUPRC 0.909 and 0.977 (0.949), and the held-out Ribo-seq track count *r* 0.751 (0.753; Supplementary Table 1).

The cell factor of a held-out eCLIP combination improves its predicted window totals (Fig. 6d). On all 16 combinations, the composed query reached a higher count *r* than both the same query without its cell factor (by 0.090 on average) and the trained query of the same RBP in its other cell line, while the profile shape changed little (mean +0.006). Over all 25 held-out tracks, on the primary metric of each modality, the composed query was higher than the query without its cell factor on 19 (two-sided sign test *P* = 0.015; Supplementary Table 8).

### 2.8 A new RBP is added by fitting one embedding

Fitting the embedding of a new RBP alone, with the encoder and decoders frozen, raised its profile *r* in the fitted cell line (Fig. 6e). Each of the eight new RBPs was fitted in K562 and in HepG2 on all validation-chromosome windows with at least five reads (Methods). Profile *r* rose by 0.026, from 0.205 with the mean of the trained RBP embeddings to 0.231 (16 of 16 fits; Wilcoxon *P* = 3.1 × 10*^−^*^5^), while window totals were unchanged.

### 2.9 Learned factors group partners, paralogues and tissues

Similarity between RBP factor embeddings, learned without any protein annotation, tracked the co-binding observed in the training eCLIP data (Spearman *ρ* 0.203) and, weakly, Pfam and UniProt annotation similarity ^119,120^ (*ρ* 0.051 and 0.053). Of 16 paralogue pairs, 10 ranked in the top decile of the first RBP’s similarities, with TIA1–TIAL1 at the 99th percentile. Cell factor embeddings group by tissue: for 166 cells and tissues, the nearest neighbour shared the tissue group in 27.9% of cases, compared with 7.9% for permuted labels (*P* = 0.0005), and the grouping held when labels were permuted only within the modality that trained each cell factor. The cell and condition factors also predict differences between tracks. For trained splicing tracks that differ only in cell, the predicted between-cell difference correlated better with the observed one than the mean prediction of the other trained cells did, on 2,391 of 2,400 pairs. The condition factor separates in vivo from in vitro structure: its predicted difference correlated with the observed one in 9 of 10 assay and cell groups.

## 3 Discussion

Separating the sequence from the experiment lets one RNA encoder learn from 27 assays of post-transcriptional regulation at once. Because the experiment enters only as a query of learned factors, the binding profile of an RBP–cell combination withheld from training is predicted from factors trained in other experiments nearly as well as that of a trained experiment. The shared model predicts all six layers, and it outperforms the tested specialists for polyadenylation and m^6^A and achieves a higher splice-site usage correlation than SpliceAI on 95 of 96 tracks. Its encoder learns RNA processing from the functional labels and ranks splice-disrupting variants without variant labels.

Label-free continued pretraining on the same windows recovers only part of this knowledge. Splice-site and ribosome-footprint labels mark exon–intron boundaries and translated regions at every nucleotide, so they supervise the architecture of a transcript directly. Polyadenylation and m^6^A prediction improved when the encoder was also supervised by the other five layers, so these two layers draw on what the other assays teach the shared encoder and factors.

Without the cell factor, or with the query of the same RBP in the other cell line, the predicted binding profile of a withheld combination changes little. The profile therefore comes from the RBP factor, in line with a sequence preference that belongs to the protein and is shared between cell lines; the cell factor improves the predicted window totals. As in epigenomic imputation ^48–50^, RNAProfile-Q shares information about cell types and assays between experiments, so a withheld combination needs no trained output of its own. It adds nucleotide-resolution profiles of six assay families predicted from RNA sequence; PaRPI ^32^ shares protein features across RBPs but classifies binding sites of one assay family. The composed query also makes the model extensible: a new RBP is added by fitting one embedding.

RNAProfile-Q leads self-supervised RNA language models ^17,18,21,22,25^ on RNA-processing read-outs and, fine-tuned on BEACON, remains a general RNA language model. PARNET ^31^, supervised by eCLIP alone, is the closest model. DNA-centric multi-assay models such as Borzoi and AlphaGenome ^45,46^ predict RNA-seq coverage and related tracks from long genomic contexts, and AlphaGenome and Pangolin ^38^ lead on splicing. On mRNABench, the models ranked above RNAProfile-Q are mRNA-specific models, a CNN trained on each task and genome language models several times its size.

A protein-sequence encoder for the RBP factor, built on a protein language model ^121^, would extend queries to RBPs without CLIP data. Because every track is addressed by a query, the decoders can score a variant separately for each layer and cell type, which allows layer-resolved variant interpretation.

## 4 Methods

### 4.1 Training data

#### Dataset

The dataset comprises 727 tracks from six modalities (Table 1): enhanced crosslinking and immunoprecipitation (eCLIP) of RNA-binding proteins (RBPs; 446 tracks, 223 signal tracks and their 223 size-matched input controls), RNA structure probing (40), RNA modification (33), alternative polyadenylation (APA; 74), splice-site usage (98) and ribosome profiling (Ribo-seq) P-site density (36). Of these, 686 tracks were used for training and 41 were held out. All tracks share one set of stranded genomic windows, so each window carries the labels of every modality that measured it. Per-modality processing is detailed in Supplementary Note 1.

#### Genome, windows and split

Sequences were taken from the hg38 (GRCh38) reference genome ^122,123^, chromosomes 1–22, with GENCODE v48 annotation ^101^; minus-strand windows are reverse-complemented, so sequences and labels are in RNA orientation. Windows of 4,096 nt were tiled over the 600-nt stranded tiles of the public PARNET eCLIP release (Zenodo record 14176118) ^31,61^, giving 101,493 training, 23,533 validation and 15,269 test windows. Training used chromosomes 1, 4–7, 10–15 and 17–22, validation chromosomes 2, 9 and 16, and testing chromosomes 3 and 8.

#### Labels

For modalities with incomplete measurement, per-track *callable* intervals mark the positions at which absence of signal counts as a zero. A position is *labelled* for a track if it carries a value or lies in a callable interval; other positions are excluded from the per-position losses. *eCLIP* : 223 ENCODE eCLIP experiments cover 150 RBPs in K562 (120 experiments) and HepG2 (103) ^15,62,63^, each with a signal track and its size-matched input (SMInput) control ^5^. The label is the number of crosslink events per nucleotide (5*^′^* ends of read 2), counted genome-wide from 669 ENCODE GRCh38 BAM files with pysam and HTSlib ^124^, replicates summed; every position is labelled. SMInput tracks are ordinary training tracks with the RBP token <INPUT>. *Structure probing* : 40 tracks from 11 studies and seven assays, from the RASP v2.0 atlas ^68^ and the original studies ^56,65–67,69–76;^ every measured value is a label, divided by the track’s 95th percentile and clipped to [0, 1], with high values indicating accessible bases. *RNA modification*: 33 tracks of single-base stoichiometry of N^6^-methyladenosine (m^6^A; 22), pseudouridine (Ψ; 6) and 5-methylcytosine (m^5^C; 5) from six assays in 25 cell types or tissues (12 studies ^7–9,78–86);^ reported sites are positives with their stoichiometry, all other target bases in the canonical exons ^125^ of callable genes are 0. *APA*: 74 tracks, one per (cell type or tissue, protocol), from 183 untreated samples of the PolyASite 2.0 atlas ^11^; the label is the cluster usage (TPM) at the single-nucleotide site that PolyASite reports for the cluster, 0 inside callable genes and around used clusters. *Splice-site usage*: 98 tracks, one per (biosample, library type) group of ENCODE RNA-seq ^62,63,97^ aligned with STAR ^126^. For each junction end *b*, SSU*_b_* = *α_b_/*(*α_b_* + *β_b_*), with *α_b_* the junction reads using *b* and *β_b_* the reads aligned continuously across *b*, adapted from SpliSER ^127^; it is placed on the exonic base at the intron boundary when *α_b_* + *β_b_* ≥ 10, and other bases covered by at least 10 reads are 0. *Ribo-seq* : 36 tracks, one per (cell type, translation inhibitor), from 319 runs of 88 BioProjects reprocessed by the RiboSeq.org Data Portal ^100^ from the Sequence Read Archive ^14,128^; the label is the depth-rescaled, run-averaged P-site density, 0 inside the exons of genes with at least 20 pooled P-sites.

#### Held-out tracks

Forty-one tracks were held out from training on all chromosomes (Supplementary Table 1). Thirty-two are eCLIP signal tracks: sixteen *held-out combinations*, an RBP measured in one cell line whose eCLIP track in the other cell line is in training (eight in K562, eight in HepG2), and sixteen tracks of eight *new RBPs*, held out in both cell lines, so their RBP factor is never trained. The other nine belong to the other modalities; each has its assay and condition in training tracks of the same modality and its cell in training tracks of at least one modality (for four of them, only in other modalities).

#### Leakage controls

Training labels that overlap the validation and test sequences of BEACON ^26^ tasks or the Spliceator test sets ^129,130^ of our splice-site probe were removed in all three splits.

#### Query factors

Each track is described by six factors: RBP, cell (cell line, cell type or tissue), assay, condition, compartment and modification type; factors that a modality does not use take a shared null token. Besides the null token, the vocabularies contain 151 RBP tokens (150 RBPs plus <INPUT>), 166 cell tokens, 27 assay tokens, 18 condition tokens, 3 compartment tokens and 3 modification tokens.

### 4.2 Model

#### Architecture

RNAProfile-Q consists of a query-agnostic sequence encoder *E_θ_*, a query encoder that maps the factors of a measurement to a query vector, and six per-modality decoders that combine the two into a per-nucleotide prediction; only the decoders see the query. *E_θ_* is a bidirectional ModernBERT encoder ^131^ with single-nucleotide tokens in the configuration of RNAElectra ^21^, with 92 million parameters. It produces **H** = *E_θ_*(*x*) ∈ R*^L×d^* for an input *x* of length *L*, and one encoder pass per window is shared by all decoders and tracks.

#### Query composition

Each track *t* has six categorical factors *m_t_* = (*m_t_*^rbp^, *m_t_*^cell^, *m_t_*^assay^, *m_t_*^cond^, *m_t_*^comp^, *m_t_*^mod^), each field *f* an embedding table *E_f_* , and the query is the sum of per-field transforms,

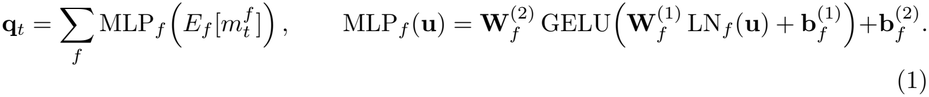

The modality is set by routing the query to its decoder. Factors do not interact before the decoder, so the query of a combination absent from training is exactly the sum of trained per-factor terms; inside the decoder they interact. During training the cell factor is at random replaced by the null token, which trains a cell-agnostic prediction.

#### FiLM decoders

Each modality has a low-rank feature-wise linear modulation (FiLM ^58^) decoder. For encoder output **H** and a requested track *t*,

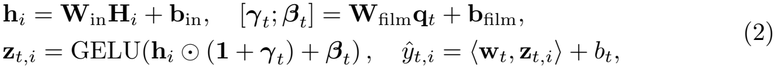

with [**w***_t_*; *b_t_*] = **W**_out_**q***_t_* + **b**_out_ and a residual depthwise convolution over positions applied to **h**. Every track-specific quantity is a linear function of **q***_t_*; the decoder holds no per-track parameters. *ŷ_t,i_* passes through a softmax over the window for the count-type modalities (eCLIP, APA, Ribo-seq), which also predict the log window total, and through a sigmoid otherwise.

#### Per-track heads

Two control heads have one parameter set per track: the *free-query* head learns one query vector per track and keeps the FiLM decoders, and the *fixed* head, following PARNET ^31^ and RBPNet ^36^, has no query and its own output weights per track. Held-out tracks never contribute to the loss and are evaluated with the same forward pass as trained tracks, without fitting; RNAProfile-Q composes their query from their factor values.

#### Training objective

The encoder was initialised with the released RNAElectra discriminator ^21^, pretrained on non-coding RNAs with ELECTRA-style replaced-token detection ^60^; all other modules were initialised randomly. RNAProfile-Q was trained on inputs of 600, 1,024 and 4,096 nt cut from the 4,096-nt training windows. eCLIP, APA and Ribo-seq use a multinomial profile loss and a log-total regression, as in BPNet and RBPNet^35,36^, with SMInput tracks down-weighted; structure probing a Huber loss on the sigmoid output; modification and splicing binary cross-entropy with soft labels on labelled positions. The encoder was also trained with replaced-token detection (RTD ^60^) on a corrupted copy of each input: a generator with the architecture of the RNAElectra generator proposes replacements and a discriminator head on the encoder output classifies every position as original or replaced; decoders read the clean input. The six modality losses and RTD were combined with a variant of dual-balancing multi-task learning (DB-MTL ^59^): losses are balanced in scale by taking logarithms, and the gradient of each task with respect to the encoder output it reads is rescaled to the largest smoothed gradient norm, while each decoder receives the unscaled gradient of its own log-loss. The balancer has no learnable parameters and no static per-modality weights. Models were implemented in PyTorch ^132^ and Hugging Face Transformers ^133^.

#### Control models

Controlled comparisons use models trained on 4,096-nt windows only, each changing one design choice of a reference joint model trained in the same way (the fixed-length model): single-modality models (one modality loss, RTD retained); the free-query and fixed-head models; random initialisation of the encoder; and label-free continued pretraining (RTD only, from RNAElectra, on the same windows), which controls for exposure to the training sequences without their labels. The encoder alone is exported for variant scoring, probes and benchmarks.

### 4.3 Evaluation

#### Evaluation sets

Predictions are scored on test chromosomes 3 and 8 in fixed, non-overlapping 8,192-nt tiles (7,468 tiles), applying a model in overlapping 4,096-nt sub-windows and taking for each position the sub-window in which it is most central. Trained-track results are reproduced on the 8,612 tiles of validation chromosomes 2 and 16 (Supplementary Table 2). m^6^A is compared with iM6A on the 2,835 tiles of chromosome 9, which iM6A’s human models did not see in training ^41^.

#### Metrics

Metrics are computed per track over its labelled positions or tiles; AUPRC is estimated by average precision ^134^. eCLIP: *profile r*, the per-tile Pearson correlation of predicted and observed profiles (5-nt running mean) over tiles with at least 10 reads, and *count r*, the Pearson correlation of predicted and observed log(1 +reads) across tiles; SMInput tracks are not scored. Structure: *reactivity r* over measured bases. Modification: site *AUPRC*, with the *base rate* (fraction of labelled bases that are sites) as the random-predictor level, and *stoichiometry r* over sites. APA: count *r*, *site AUPRC* for whether a tile contains a used poly(A) site, scored by the predicted log total, *top-1 accuracy* (predicted-profile maximum within ±25 nt of an observed site) and profile *r*. Splicing: *splice-site AUPRC* and *splice-site usage r* over sites. Ribo-seq: count and profile *r* of P-site density.

#### Tracks and aggregation

We scored 504 tracks (Supplementary Table 1): 463 trained tracks (191 eCLIP signal, 36 structure, 32 modification, 73 APA, 96 splicing, 35 Ribo-seq), 25 held-out combinations whose factors were each trained and 16 eCLIP tracks of eight new RBPs. Metrics were averaged without weighting within each (modality, role) group; m^6^A results average the 21 trained m^6^A tracks. Joint and single-modality models are compared per track in Supplementary Table 3 and Supplementary Fig. 1.

#### Specialist models

Specialists were run with released weights and scored with our metric code against every track of the modality, on the labels and tiles used for RNAProfile-Q. None can be conditioned on our cell types, so one prediction per tile is scored against all tracks; to match this, we also scored the null-cell query of RNAProfile-Q. SpliceAI ^37^ (v1.3.1) gives splice-site probability; Pangolin ^38^ (v1.0.2) and AlphaGenome ^46^ splice-site probability and usage; AlphaGenome and Borzoi ^45^ APA from predicted RNA-seq coverage; APARENT2 ^40^ APA from cleavage probability; and iM6A ^41^ per-adenosine m^6^A probability.

#### Zero-shot variant scoring

As in the PARNET protocol ^31^, the score is the cosine distance between the per-nucleotide embeddings of the reference and alternative 601-nt GRCh38 windows centred on the variant, averaged over the central 11 positions for MutSpliceDB and the central 101 for SpliceBench; it uses no variant labels. *SpliceBench*, the six-gene set of Smith and Kitzman ^102,103^, has 3,912 single-nucleotide variants, 1,060 splice-disrupting, from mutagenesis screens of BRCA1 ^108^, POU1F1 ^111^, MST1R ^110^, WT1 ^112^ and FAS ^109^ and clinical MLH1 variants; because distances are not calibrated across loci, AUROC and AUPRC are also averaged over the six genes (*six-gene average*). *MutSpliceDB* ^113^: 425 positives from the variants distributed with the PARNET code and 2,473 gnomAD ^135,136^ single-base substitutions within ±50 nt of a positive as negatives. The *distance baseline* scores a variant by minus its distance to the nearest annotated splice site (GENCODE v44 basic ^137^; Supplementary Table 6). Percentile 95% intervals come from 10,000 paired bootstrap resamples ^138^ (Supplementary Table 5). PARNET values are those reported by its authors.

#### Frozen probes

We used the datasets and splits of the PARNET downstream suite ^31^: a multilayer perceptron was trained on frozen embeddings, mean-pooled over the sequence except for splice sites, where it is applied per position and averaged. Read-outs are test accuracy for RNA family, ncRNA sub-family and genomic region (GENCODE v40 ^137,139^; stratified 80/20 split); pooled out-of-fold Pearson *r* for lncRNA half-life (2,077 MCF7 lncRNAs ^140,141^) and for translation efficiency in four sets ^104–107,142–144^ with gene-grouped ten-fold cross-validation; AUROC for intron retention in 1,015 cancer cell lines ^145–148^; and out-of-fold AUPRC for donors and acceptors of the Spliceator set ^129,130^. Baseline encoders, RNAElectra ^21^, RNA-FM ^17^, RiNALMo ^18^, Orthrus ^25^ and structRFM ^22^, were used with published weights and official code. The training-condition controls of Fig. 4c are the control models above (Supplementary Table 7).

#### BEACON

We used 12 of the 13 BEACON tasks ^26^ with the benchmark’s splits; vaccine degradation, scored by an error, was not used. Structure: secondary structure ^149,150^ (F1), contact ^151–153^ (long-range top-*L* precision) and distance maps and structure-score imputation ^154^ (Pearson *r*^2^). Function: splice sites ^37^ (top-*k* accuracy), APA isoform usage ^155^ and mean ribosome loading ^156^ (*R*^2^), ncRNA family ^157,158^ (accuracy) and RNA modification ^159^ (AUROC). Engineering: programmable RNA switches ^160^ (Pearson *r*^2^) and CRISPR on- and off-target activity ^161^ (Spearman correlation). All encoder weights were fine-tuned with the protocol of the RNAElectra preprint ^21^ in the BEACON harness. RNAElectra values are from its preprint, those of RNA-FM ^17^, RNA-MSM ^162^, SpliceBERT ^23^, UTR-LM ^24^, 3UTRBERT ^163^ and BEACON-B from Table 3 of the BEACON paper (for several variants, the one with the highest 12-task mean).

#### mRNABench

We probed frozen embeddings on the camera-ready release of mRNABench ^114^: 13 dataset groups, 21 datasets when cell lines, species, reporter sets and variant subsets count separately, covering ribosome load ^156,164^, polyadenylation ^155^, internal ribosome entry sites ^24,165,166^, RBP and miRNA binding ^5,15,167,168^, UTR variant effects ^169,170^, half-life ^42,171^, translation efficiency ^43^, RNA lifecycle ^172^ and localisation ^173^, scored by Pearson *r* or AUPRC. Linear probes followed the benchmark’s pipeline and published splits, and scores were aggregated into z-scores against the published models as in its Table 9; RNAProfile-Q and RNAElectra were each ranked as if alone added to the 79 published models. mRNA-specific models were pretrained only on mRNA sequences or parts of them; other RNA models on RNA not restricted to mRNA.

#### Query analyses

The *null-cell query* replaces a track’s cell by the null token. A *sibling* of track *t* is a trained track of the same modality whose query differs only in cell; for eCLIP, the same RBP in the other cell line. For each held-out combination we compared the composed query with the null-cell query and with sibling controls; the *untrained-RBP level* is the mean profile *r* of the 16 new-RBP tracks (Supplementary Table 1). Binding enrichment over input on 1-kb test-tile bins, 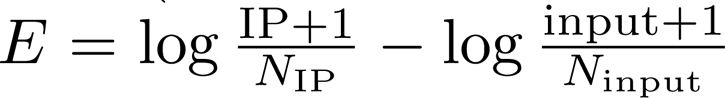 (*N*, track totals), was predicted from the signal and input queries and its Pearson *r* with observed *E* compared with the median for the other trained RBPs of the cell line. Per-track heads were compared with the composed query on the held-out combinations (Supplementary Table 9). For a new RBP, only its embedding was fitted, from the mean of the trained RBP embeddings, on the eCLIP loss with validation-chromosome windows of one cell line, and scored on the test tiles of both cell lines.

#### Factor space

We compared factor embeddings MLP*_f_* (*E_f_* [*m*]) by centred cosine similarity. For the 142 trained RBPs, similarity was related by Spearman correlation to observed co-binding (correlation of 1-kb-bin enrichment over SMInput within a cell) and to Pfam ^119^ and UniProt ^120^ annotation similarity; each of 16 paralogue pairs is scored by the percentile rank of its similarity among all partners of the first RBP. The 166 cells and tissues were mapped to 21 tissue or lineage groups and scored by nearest-neighbour agreement against label permutations, also restricted within the modality that trained each cell. Between-cell and in vivo minus in vitro differences were correlated with observed differences over matched units of the test tiles; the control is the mean prediction of the other trained cells.

#### Statistics

Paired comparisons on the same tracks and tiles report the mean difference and win counts; with at least five pairs we applied the two-sided Wilcoxon signed-rank test ^118^, and pooled sign counts over heterogeneous held-out tracks used the two-sided sign test. These tests treat tracks as replicates.

## Data availability

All training labels were derived from public data. eCLIP: 223 ENCODE eCLIP experiments in K562 and HepG2 and their size-matched input controls ^5,15^, obtained from the ENCODE portal (https://www.encodeproject.org) ^62,63^ as 669 GRCh38 BAM files; window regions and the chromosome split were derived from the PARNET eCLIP release (Zenodo record 14176118) ^61^. Structure probing: processed hg38 tracks from RASP v2.0 (https://rasp2.zhanglab.net)^68^ and the original deposits of the producing studies: DMS-seq ^70^ (GEO GSE45803), DMS-MaPseq ^69^ (GSE84537), compartment-resolved icSHAPE^74^ (GSE117840), icSHAPE in five of the seven cell types profiled for PrismNet ^56^ (GSE145805), icSHAPE from the PARIS study ^75^ (GSE74353) and fSHAPE/icSHAPE ^65^ (GSE149767), together with icSHAPE/icLASER ^73^, smartSHAPE ^76^, PARS ^72^ and Keth-seq ^71^ tracks distributed through RASP, and DMS-TRAM-seq profiles ^66,67^ (Zenodo record 15261543). RNA modification, retrieved from GEO ^174^ unless stated otherwise: GLORI ^7^ (GSE210563); m^6^A-SAC-seq, Supplementary Data 1 of the original study ^8^; BID-seq ^9^ (GSE179798); UBS-seq ^86^ (GSE225614); GLORI after FAM50A degradation ^79^ (GSE344149); GLORI of A549, human embryonic stem and Jurkat cells ^83^ (GSE290408); GLORI after METTL3 inhibition ^85^ (GSE312511); GLORI in bladder cancer ^78^ (GSE281749); m^6^A-SAC-seq in CD4^+^ T cells ^81^ (GSE280563); BID-seq in reprogramming ^84^ (GSE310770) and in HCT116 cells ^82^ (GSE288120); and m^5^C bisulfite sequencing ^80^ (GSE240569). Polyadenylation: PolyASite 2.0 atlas ^11^, release atlas.clusters.2.0.GRCh38.96. Splice-site usage: 196 ENCODE RNA-seq BAM files (GRCh38), including EN-TEx tissues ^62,98^ and Roadmap Epigenomics samples ^99^. Ribo-seq: P-site tracks from the RiboSeq.org Data Portal (https://rdp.ucc.ie) ^100^ for 319 Sequence Read Archive ^128^ runs from 88 BioProjects. Reference genome GRCh38 ^122^ and GENCODE v48 annotation ^101^. Evaluation data: GENCODE v40 transcripts and the GENCODE v44 basic annotation ^137^; Spliceator splice-site sets ^129^ (https://www.lbgi.fr/ spliceator); lncRNA chromatin-dissociation half-times ^140,141^ (GEO GSE218726; Zenodo record 8274758); intron retention in Cancer Cell Line Encyclopedia RNA-seq ^146^ as quantified by Anglada-Girotto and colleagues ^147,148^ (figshare record 27835518); translation efficiency from four ribosome-profiling studies, the Alexaki set ^104^ as processed in the TranslateLSTM study ^143,144^ (Zenodo record 13133725) and the Andreev ^105^ (GEO GSE55195), Wein ^106^ (GSE56148) and Hsieh ^107^ (GSE35469) sets as processed by Cao and colleagues ^142^ (GitHub zzz2010/5UTR_Optimizer) on GENCODE v17 transcripts ^175^; MutSpliceDB ^113^ variants as curated in the PARNET repository ^31^, with allele-frequency controls from gnomAD ^135^ (GATK resource bundle file af-only-gnomad.hg38.vcf.gz ^136^); SpliceBench ^102,103^ (Zenodo record 8351879); the BEACON benchmark ^26^; and the 21 mRNABench datasets ^114^, which the mRNABench package downloads from their sources, with the leaderboard file of its camera-ready release (https://github.com/morrislab/mRNABench, file paper/leaderboard_results.parquet on branch t_dev at commit 8db9e1c4). The harmonised 727-track dataset will be made publicly available upon publication. It comprises labels, masks, windows and splits, the leakage exclusions, the fixed evaluation tiles, the held-out track definitions and model predictions.

## Code availability

Code for data processing, training, encoder export and the full evaluation suite (evaluation on test chromosomes, query analyses, zero-shot variant scoring, frozen probes, the BEACON harness and the mRNABench probe scripts) will be made publicly available upon publication, together with the trained weights of RNAProfile-Q and of the control models. The exported encoder will be released as stand-alone weights, a ModernBERT-compatible model for Hugging Face Transformers. Published models were run from their public releases under their own licences: SpliceAI ^37^, Pangolin ^38^, AlphaGenome ^46^, Borzoi ^45^, APARENT2 ^40^, iM6A ^41^, RNA-FM ^17^, RiNALMo ^18^, Orthrus ^25^ and structRFM ^22^. RNAElectra ^21^ was run from the weights of its study. SpliceAI was run at release 1.3.1 (commit 03f42437) and Pangolin at release 1.0.2 (commit 5cf94b8). The other releases were AlphaGenome alphagenome_research commit 3eecf48e with the Hugging Face checkpoint google/alphagenome-all-folds at revision a8f293a7; the official Borzoi human replicates f0–f3, scored with borzoi-pytorch 0.5.1; APARENT2 johli/aparent-resnet commit a745736a; iM6A ke-laboratory/iM6A commit 25a88d15; RNA-FM cuhkaih/rnafm at revision 91d4a46d; RiNALMo weights from Zenodo record 15043668 with lbcb-sci/RiNALMo commit 2c2c5c14; Orthrus quietflamingo/orthrus-large-4-track at revision f8be7423 with the modelling code of antichronology/orthrus-4-track at revision 1326c689; and structRFM heqin-zhu/structRFM commit 13be908 with its release checkpoint. The mRNABench evaluation used the mRNABench package ^114^ version 2.0.0 (https://github.com/ morrislab/mRNABench, branch t_dev, commit 8db9e1c4). Models were implemented in PyTorch ^132^ and Hugging Face Transformers ^133^; statistics used SciPy ^176^ and scikit-learn ^134^.

## Acknowledgements

We thank the ENCODE Consortium and the laboratories that generated the public datasets used in this study. We acknowledge the National Computational Infrastructure (NCI), Australia, for providing computational resources and support.

## Author contributions

K.D., L.L., B.P. and J.W. conceived the study. K.D. designed the model. K.D. and L.L. performed the experiments. B.P. and J.W. coordinated and supervised the study. All authors contributed to writing the manuscript and approved the final version.

## References

[1] Moore, M. J. From birth to death: The complex lives of eukaryotic mRNAs. Science 309, 1514–1518 (2005).

[2] Gerstberger, S., Hafner, M. & Tuschl, T. A census of human RNA-binding proteins. Nature Reviews Genetics 15, 829–845 (2014).

[3] Hentze, M. W., Castello, A., Schwarzl, T. & Preiss, T. A brave new world of RNA-binding proteins. Nature Reviews Molecular Cell Biology 19, 327–341 (2018).

[4] Lee, F. C. & Ule, J. Advances in CLIP technologies for studies of Protein-RNA interactions. Molecular Cell 69, 354–369 (2018).

[5] Van Nostrand, E. L. et al. Robust transcriptome-wide discovery of RNA-binding protein binding sites with enhanced CLIP (eCLIP). Nature Methods 13, 508–514 (2016).

[6] Spitale, R. C. & Incarnato, D. Probing the dynamic RNA structurome and its functions. Nature Reviews Genetics 24, 178–196 (2023).

[7] Liu, C. et al. Absolute quantification of single-base m6A methylation in the mammalian transcriptome using GLORI. Nature Biotechnology 41, 355–366 (2023).

[8] Hu, L. et al. m6A RNA modifications are measured at single-base resolution across the mammalian transcriptome. Nature Biotechnology 40, 1210–1219 (2022).

[9] Dai, Q. et al. Quantitative sequencing using BID-seq uncovers abundant pseudouridines in mammalian mRNA at base resolution. Nature Biotechnology 41, 344–354 (2023).

[10] Tian, B. & Manley, J. L. Alternative polyadenylation of mRNA precursors. Nature Reviews Molecular Cell Biology 18, 18–30 (2017).

[11] Herrmann, C. J. et al. PolyASite 2.0: a consolidated atlas of polyadenylation sites from 3’ end sequencing. Nucleic Acids Research 48, D174–D179 (2020). PMID: 31617559.

[12] Baralle, F. E. & Giudice, J. Alternative splicing as a regulator of development and tissue identity. Nature Reviews Molecular Cell Biology 18, 437–451 (2017).

[13] Irimia, M. et al. A highly conserved program of neuronal microexons is misregulated in autistic brains. Cell 159, 1511–1523 (2014).

[14] Ingolia, N. T., Ghaemmaghami, S., Newman, J. R. S. & Weissman, J. S. Genome-Wide analysis in vivo of translation with nucleotide resolution using ribosome profiling. Science 324, 218–223 (2009).

[15] Van Nostrand, E. L. et al. A large-scale binding and functional map of human RNA-binding proteins. Nature 583, 711–719 (2020).

[16] Van Nostrand, E. L. et al. Principles of RNA processing from analysis of enhanced CLIP maps for 150 RNA binding proteins. Genome Biology 21, 90 (2020).

[17] Chen, J., et al. Interpretable RNA foundation model from unannotated data for highly accurate RNA structure and function predictions. *arXiv preprint arXiv:2204.00300* (2022).

[18] Penić, R. J., Vlašić, T., Huber, R. G., Wan, Y. & Šikić, M. RiNALMo: general-purpose RNA language models can generalize well on structure prediction tasks. Nature Communications 16, 5671 (2025).

[19] Yin, W. et al. ERNIE-RNA: an RNA language model with structure-enhanced representations. Nature Communications 16, 10076 (2025).

[20] Zou, S., et al. A large-scale foundation model for RNA function and structure prediction. bioRxiv (2024).

[21] Ding, K., Liu, L., Parker, B. & Wen, J. RNAElectra: An ELECTRA-style RNA foundation model for RNA regulatory inference. bioRxiv (2026).

[22] Zhu, H. et al. An open structure-guided RNA foundation model for generalizable prediction. Nature (2026).

[23] Chen, K. et al. Self-supervised learning on millions of primary RNA sequences from 72 vertebrates improves sequence-based RNA splicing prediction. Briefings in Bioinformatics 25, bbae163 (2024).

[24] Chu, Y. et al. A 5*^′^* UTR language model for decoding untranslated regions of mRNA and function predictions. Nature Machine Intelligence 6, 449–460 (2024).

[25] Fradkin, P. et al. Orthrus: toward evolutionary and functional RNA foundation models. Nature Methods 23, 935–945 (2026).

[26] Ren, Y. et al. BEACON: benchmark for comprehensive RNA tasks and language models. Advances in Neural Information Processing Systems 37, 92891–92921 (2024). NeurIPS 2024 Datasets and Benchmarks Track; arXiv:2406.10391.

[27] Zablocki, L. I. et al. Comprehensive benchmarking of large language models for RNA secondary structure prediction. Briefings in Bioinformatics 26, bbaf137 (2025).

[28] Tang, Z., Somia, N., Yu, Y. & Koo, P. K. Evaluating the representational power of pre-trained DNA language models for regulatory genomics. Genome Biology 26, 203 (2025).

[29] You, N. et al. Benchmarking pre-trained genomic language models for RNA sequence-related predictive applications. Nature Communications 17, 223 (2025).

[30] Boyd, N. et al. ATOM-1: A foundation model for RNA structure and function built on chemical mapping data. bioRxiv (2023).

[31] Moyon, L., et al. PARNET: a CLIP-seq-based foundation model for RNA sequence representation learning. bioRxiv (2026).

[32] Peng, L. et al. PaRPI predicts RNA–protein interactions from cross-protocol and cross-batch RNA-binding protein datasets. Communications Biology 8, 1396 (2025).

[33] Alipanahi, B., Delong, A., Weirauch, M. T. & Frey, B. J. Predicting the sequence specificities of DNA- and RNA-binding proteins by deep learning. Nature Biotechnology 33, 831–838 (2015).

[34] Zhou, J. & Troyanskaya, O. G. Predicting effects of noncoding variants with deep learning–based sequence model. Nature Methods 12, 931–934 (2015).

[35] Avsec, Ž., et al. Base-resolution models of transcription-factor binding reveal soft motif syntax. Nature Genetics 53, 354–366 (2021).

[36] Horlacher, M. et al. Towards in silico CLIP-seq: predicting protein-RNA interaction via sequence-to-signal learning. Genome Biology 24, 180 (2023).

[37] Jaganathan, K. et al. Predicting Splicing from Primary Sequence with Deep Learning. Cell 176, 535–548.e24 (2019).

[38] Zeng, T. & Li, Y. I. Predicting RNA splicing from DNA sequence using Pangolin. Genome Biology 23, 103 (2022).

[39] You, N. et al. SpliceTransformer predicts tissue-specific splicing linked to human diseases. Nature Communications 15, 9129 (2024).

[40] Linder, J., Koplik, S. E., Kundaje, A. & Seelig, G. Deciphering the impact of genetic variation on human polyadenylation using APARENT2. Genome Biology 23, 232 (2022).

[41] Luo, Z., Zhang, J., Fei, J. & Ke, S. Deep learning modeling m6A deposition reveals the importance of downstream cis-element sequences. Nature Communications 13, 2720 (2022).

[42] Agarwal, V. & Kelley, D. R. The genetic and biochemical determinants of mRNA degradation rates in mammals. Genome Biology 23, 245 (2022).

[43] Zheng, D. et al. Predicting the translation efficiency of messenger RNA in mammalian cells. Nature Biotechnology 44, 783–796 (2026).

[44] Avsec, Ž., et al. Effective gene expression prediction from sequence by integrating long-range interactions. Nature Methods 18, 1196–1203 (2021).

[45] Linder, J., Srivastava, D., Yuan, H., Agarwal, V. & Kelley, D. R. Predicting RNA-seq coverage from DNA sequence as a unifying model of gene regulation. Nature Genetics 57, 949–961 (2025).

[46] Avsec, Ž., et al. Advancing regulatory variant effect prediction with AlphaGenome. Nature 649, 1206–1218 (2026).

[47] Celaj, A., et al. An RNA foundation model enables discovery of disease mechanisms and candidate therapeutics. bioRxiv (2023). Preprint.

[48] Ernst, J. & Kellis, M. Large-scale imputation of epigenomic datasets for systematic annotation of diverse human tissues. Nature Biotechnology 33, 364–376 (2015).

[49] Durham, T. J., Libbrecht, M. W., Howbert, J. J., Bilmes, J. & Noble, W. S. PREDICTD PaRallel Epigenomics Data Imputation with Cloud-based Tensor Decomposition. Nature Communications 9, 1402 (2018).

[50] Schreiber, J., Durham, T., Bilmes, J. & Noble, W. S. Avocado: a multi-scale deep tensor factorization method learns a latent representation of the human epigenome. Genome Biology 21, 81 (2020).

[51] Morrow, A. K., Hughes, J. W., Singh, J., Joseph, A. D. & Yosef, N. Epitome: predicting epigenetic events in novel cell types with multi-cell deep ensemble learning. Nucleic Acids Research 49, e110–e110 (2021).

[52] Yuan, H. & Kelley, D. R. scBasset: sequence-based modeling of single-cell ATAC-seq using convolutional neural networks. Nature Methods 19, 1088–1096 (2022).

[53] Balderson, B., et al. Comprehensive molecular impact mapping of common and rare variants at GWAS loci. bioRxiv (2025).

[54] Ray, D. et al. A compendium of RNA-binding motifs for decoding gene regulation. Nature 499, 172–177 (2013).

[55] Dominguez, D. et al. Sequence, structure, and context preferences of human RNA binding proteins. Molecular Cell 70, 854–867.e9 (2018).

[56] Sun, L. et al. Predicting dynamic cellular protein–RNA interactions by deep learning using in vivo RNA structures. Cell Research 31, 495–516 (2021).

[57] Zaccara, S., Ries, R. J. & Jaffrey, S. R. Reading, writing and erasing mRNA methylation. Nature Reviews Molecular Cell Biology 20, 608–624 (2019).

[58] Perez, E., Strub, F., De Vries, H., Dumoulin, V. & Courville, A. FiLM: Visual reasoning with a general conditioning layer. Proceedings of the AAAI Conference on Artificial Intelligence 32 (2018).

[59] Lin, B. et al. Dual-balancing for multi-task learning. Neural Networks 195, 108317 (2026).

[60] Clark, K., Luong, M.-T., Le, Q. V. & Manning, C. D. ELECTRA: Pre-training text encoders as discriminators rather than generators. International Conference on Learning Representations (ICLR) (2020). URL https://openreview.net/forum?id=r1xMH1BtvB.

[61] Horlacher, M. PanRBPNet ENCODE dataset (filtered by min max-positional CL count of 5, across eCLIP and SMInput). Zenodo (2024).

[62] The ENCODE Project Consortium et al. Expanded encyclopaedias of DNA elements in the human and mouse genomes. Nature 583, 699–710 (2020).

[63] Luo, Y. et al. New developments on the Encyclopedia of DNA Elements (ENCODE) data portal. Nucleic Acids Research 48, D882–D889 (2020).

[64] Spitale, R. C. et al. Structural imprints in vivo decode RNA regulatory mechanisms. Nature 519, 486–490 (2015).

[65] Corley, M. et al. Footprinting SHAPE-eCLIP reveals transcriptome-wide hydrogen bonds at RNA-Protein interfaces. Molecular Cell 80, 903–914.e8 (2020).

[66] Farenhem, K., Whitfield, T. W., Chouloute, A. & Jain, A. Transcriptome-wide RNA accessibility mapping reveals structured RNA elements and pervasive conformational rearrangements under stress. bioRxiv (2025).

[67] Farenhem, K. Human RNA MaP mutational profiles. Zenodo (2025).

[68] Mu, K., Fei, Y., Xu, Y. & Zhang, Q. C. RASP v2.0: an updated atlas for RNA structure probing data. Nucleic Acids Research 53, D211–D219 (2025).

[69] Zubradt, M. et al. DMS-MaPseq for genome-wide or targeted RNA structure probing in vivo. Nature Methods 14, 75–82 (2017).

[70] Rouskin, S., Zubradt, M., Washietl, S., Kellis, M. & Weissman, J. S. Genome-wide probing of RNA structure reveals active unfolding of mRNA structures in vivo. Nature 505, 701–705 (2014).

[71] Weng, X. et al. Keth-seq for transcriptome-wide RNA structure mapping. Nature Chemical Biology 16, 489–492 (2020).

[72] Wan, Y. et al. Landscape and variation of RNA secondary structure across the human transcriptome. Nature 505, 706–709 (2014).

[73] Chan, D. et al. Diverse functional elements in RNA predicted transcriptome-wide by orthogonal RNA structure probing. Nucleic Acids Research 49, 11868– 11882 (2021).

[74] Sun, L. et al. RNA structure maps across mammalian cellular compartments. Nature Structural & Molecular Biology 26, 322–330 (2019).

[75] Lu, Z. et al. RNA duplex map in living cells reveals Higher-Order transcriptome structure. Cell 165, 1267–1279 (2016).

[76] Piao, M. et al. An ultra low-input method for global RNA structure probing uncovers Regnase-1-mediated regulation in macrophages. Fundamental Research 2, 2–13 (2022).

[77] Sun, H. et al. Mild and ultrafast GLORI enables absolute quantification of m6A methylome from low-input samples. Nature Methods 22, 1226–1236 (2025).

[78] Koch, J. et al. The bladder cancer m6A landscape is defined by global methylation dilution and focal 3’-UTR hypermethylation. EMBO Reports 27, 2118–2143 (2026).

[79] Dai, L., et al. Single-base-resolution m6A profiling by GLORI-seq following acute FAM50A degradation in HepG2 cells. NCBI Gene Expression Omnibus, accession GSE344149 (2026). URL https://www.ncbi.nlm.nih.gov/geo/query/acc.cgi?acc=GSE344149.

[80] Chen, S.-Y. et al. Transcriptome-wide RNA 5-methylcytosine profiles of human iPSCs and iPSC-derived cardiomyocytes. Scientific Data 11, 1378 (2024).

[81] Huang, S. et al. Single-base m^6^A epitranscriptomics reveals novel HIV-1 host interaction targets in primary CD4^+^ T cells. Journal of Virology 99, e01536–25 (2025).

[82] Zhao, Y. et al. Pseudouridylation of 7SK by PUS7 regulates Pol II transcription elongation. Nature Communications 16, 9595 (2025).

[83] Huang, Z. et al. Comprehensive profiling of N^6^-methyladnosine (m^6^A) readouts reveals novel m^6^A readers that regulate human embryonic stem cell differentiation. Advanced Science 13, e10075 (2026).

[84] Cai, H. et al. PUS7 pseudouridylation of 7SK orchestrates human somatic cell reprogramming into iPS cells. Nature Chemical Biology (2026).

[85] Fischl, H., et al. Inhibition of METTL3 by STC-15 induces RNA misprocessing that results in dsRNA formation and activates innate immunity. bioRxiv (2025).

[86] Dai, Q. et al. Ultrafast bisulfite sequencing detection of 5-methylcytosine in DNA and RNA. Nature Biotechnology 42, 1559–1570 (2024). PMID: 38168991.

[87] Fu, Y. et al. Differential genome-wide profiling of tandem 3’ UTRs among human breast cancer and normal cells by high-throughput sequencing. Genome Research 21, 741–747 (2011).

[88] Lianoglou, S., Garg, V., Yang, J. L., Leslie, C. S. & Mayr, C. Ubiquitously transcribed genes use alternative polyadenylation to achieve tissue-specific expression. Genes & Development 27, 2380–2396 (2013).

[89] Hoque, M. et al. Analysis of alternative cleavage and polyadenylation by 3’ region extraction and deep sequencing. Nature Methods 10, 133–139 (2013).

[90] Derti, A. et al. A quantitative atlas of polyadenylation in five mammals. Genome Research 22, 1173–1183 (2012).

[91] Jan, C. H., Friedman, R. C., Ruby, J. G. & Bartel, D. P. Formation, regulation and evolution of Caenorhabditis elegans 3’UTRs. Nature 469, 97–101 (2011).

[92] Moll, P., Ante, M., Seitz, A. & Reda, T. QuantSeq 3’ mRNA sequencing for RNA quantification. Nature Methods 11, i–iii (2014).

[93] Hwang, H.-W. et al. PAPERCLIP identifies MicroRNA targets and a role of CstF64/64tau in promoting non-canonical poly(A) site usage. Cell Reports 15, 423–435 (2016).

[94] Ozsolak, F. et al. Comprehensive polyadenylation site maps in yeast and human reveal pervasive alternative polyadenylation. Cell 143, 1018–1029 (2010).

[95] Martin, G., Gruber, A. R., Keller, W. & Zavolan, M. Genome-wide analysis of Pre-mRNA 3’ end processing reveals a decisive role of human cleavage factor I in the regulation of 3’ UTR length. Cell Reports 1, 753–763 (2012).

[96] Shepard, P. J. et al. Complex and dynamic landscape of RNA polyadenylation revealed by PAS-Seq. RNA 17, 761–772 (2011).

[97] The ENCODE Project Consortium. An integrated encyclopedia of DNA elements in the human genome. Nature 489, 57–74 (2012).

[98] Rozowsky, J. et al. The EN-TEx resource of multi-tissue personal epigenomes & variant-impact models. Cell 186, 1493–1511.e40 (2023).

[99] Roadmap Epigenomics Consortium et al. Integrative analysis of 111 reference human epigenomes. Nature 518, 317–330 (2015).

[100] Tierney, J. A. S. et al. RiboSeq.Org: an integrated suite of resources for ribosome profiling data analysis and visualization. Nucleic Acids Research 53, D268–D274 (2025).

[101] Mudge, J. M. et al. GENCODE 2025: reference gene annotation for human and mouse. Nucleic Acids Research 53, D966–D975 (2025).

[102] Smith, C. & Kitzman, J. O. Benchmarking splice variant prediction algorithms using massively parallel splicing assays. Genome Biology 24, 294 (2023).

[103] Smith, C. & Kitzman, J. Benchmarking splice variant prediction algorithms using massively parallel splicing assays. Zenodo (2023).

[104] Alexaki, A. et al. Ribosome profiling of HEK293T cells overexpressing codon optimized coagulation factor IX. F1000Research 9, 174 (2020).

[105] Andreev, D. E. et al. Translation of 5*^′^* leaders is pervasive in genes resistant to eIF2 repression. eLife 4, e03971 (2015).

[106] Wein, N. et al. Translation from a DMD exon 5 IRES results in a functional dystrophin isoform that attenuates dystrophinopathy in humans and mice. Nature Medicine 20, 992–1000 (2014).

[107] Hsieh, A. C. et al. The translational landscape of mTOR signalling steers cancer initiation and metastasis. Nature 485, 55–61 (2012).

[108] Findlay, G. M. et al. Accurate classification of BRCA1 variants with saturation genome editing. Nature 562, 217–222 (2018).

[109] Julien, P., Minana, B., Baeza-Centurion, P., Valcárcel, J. & Lehner, B. The complete local genotype–phenotype landscape for the alternative splicing of a human exon. Nature Communications 7, 11558 (2016).

[110] Braun, S. et al. Decoding a cancer-relevant splicing decision in the RON proto-oncogene using high-throughput mutagenesis. Nature Communications 9, 3315 (2018).

[111] Gergics, P. et al. High-throughput splicing assays identify missense and silent splice-disruptive POU1F1 variants underlying pituitary hormone deficiency. The American Journal of Human Genetics 108, 1526–1539 (2021).

[112] Smith, C. et al. High-Throughput Splicing Assays Identify Known and Novel WT1 Exon 9 Variants in Nephrotic Syndrome. Kidney International Reports 8, 2117–2125 (2023).

[113] Palmisano, A., Vural, S., Zhao, Y. & Sonkin, D. MutSpliceDB: a database of splice sites variants with RNA-seq based evidence on effects on splicing. Human Mutation 42, 342–345 (2021).

[114] Shi, R. I., et al. mRNABench: A curated benchmark for mature mRNA property and function prediction. bioRxiv (2025).

[115] Brixi, G. et al. Genome modelling and design across all domains of life with Evo 2. Nature 652, 1349–1361 (2026).

[116] Boshar, S. et al. A multispecies foundation model for genome function prediction, gene annotation and sequence design. bioRxiv (2025). Preprint.

[117] Wu, W. et al. GENERator: A Long-Context Generative Genomic Foundation Model. arXiv (2025). Preprint.

[118] Wilcoxon, F. Individual comparisons by ranking methods. Biometrics Bulletin 1, 80 (1945).

[119] Mistry, J. et al. Pfam: The protein families database in 2021. Nucleic Acids Research 49, D412–D419 (2021).

[120] The UniProt Consortium et al. UniProt: the Universal Protein Knowledgebase in 2025. Nucleic Acids Research 53, D609–D617 (2025).

[121] Lin, Z. et al. Evolutionary-scale prediction of atomic-level protein structure with a language model. Science 379, 1123–1130 (2023).

[122] Schneider, V. A. et al. Evaluation of GRCh38 and de novo haploid genome assemblies demonstrates the enduring quality of the reference assembly. Genome Research 27, 849–864 (2017).

[123] Kent, W. J. et al. The human genome browser at UCSC. Genome Research 12, 996–1006 (2002).

[124] Bonfield, J. K. et al. HTSlib: C library for reading/writing high-throughput sequencing data. GigaScience 10, giab007 (2021).

[125] Dyer, S. C. et al. Ensembl 2025. Nucleic Acids Research 53, D948–D957 (2025).

[126] Dobin, A. et al. STAR: ultrafast universal RNA-seq aligner. Bioinformatics 29, 15–21 (2013).

[127] Dent, C. I., et al. Quantifying splice-site usage: a simple yet powerful approach to analyze splicing. NAR Genomics and Bioinformatics 3, lqab041 (2021).

[128] Leinonen, R., Sugawara, H., Shumway, M. & on behalf of the International Nucleotide Sequence Database Collaboration. The sequence read archive. Nucleic Acids Research 39, D19–D21 (2011).

[129] Scalzitti, N. et al. Spliceator: multi-species splice site prediction using convolutional neural networks. BMC Bioinformatics 22, 561 (2021).

[130] Scalzitti, N., Jeannin-Girardon, A., Collet, P., Poch, O. & Thompson, J. D. A benchmark study of ab initio gene prediction methods in diverse eukaryotic organisms. BMC Genomics 21, 293 (2020).

[131] Warner, B. et al. Smarter, better, faster, longer: A modern bidirectional encoder for fast, memory efficient, and long context finetuning and inference. Proceedings of the 63rd Annual Meeting of the Association for Computational Linguistics (Volume 1: Long Papers) 2526–2547 (2025).

132. Paszke, A., et al. PyTorch: An imperative style, high-performance deep learning library. Advances in Neural Information Processing Systems 32 (2019). URL https://papers.nips.cc/paper_files/paper/2019/hash/bdbca288fee7f92f2bfa9f7012727740-Abstract.html.

[133] Wolf, T. et al. Transformers: State-of-the-art natural language processing. Proceedings of the 2020 Conference on Empirical Methods in Natural Language Processing: System Demonstrations 38–45 (2020).

[134] Pedregosa, F. et al. Scikit-learn: Machine learning in Python. Journal of Machine Learning Research 12, 2825–2830 (2011). URL http://jmlr.org/papers/v12/pedregosa11a.html.

[135] Karczewski, K. J. et al. The mutational constraint spectrum quantified from variation in 141,456 humans. Nature 581, 434–443 (2020).

[136] McKenna, A. et al. The Genome Analysis Toolkit: A MapReduce framework for analyzing next-generation DNA sequencing data. Genome Research 20, 1297–1303 (2010).

[137] Frankish, A. et al. GENCODE: reference annotation for the human and mouse genomes in 2023. Nucleic Acids Research 51, D942–D949 (2023).

[138] Efron, B. Bootstrap methods: Another look at the jackknife. The Annals of Statistics 7, 1–26 (1979).

[139] Harrison, P. W. et al. Ensembl 2024. Nucleic Acids Research 52, D891–D899 (2024).

[140] Ntini, E., Budach, S., Vang Ørom, U. A. & Marsico, A. Genome-wide measurement of RNA dissociation from chromatin classifies transcripts by their dynamics and reveals rapid dissociation of enhancer lncRNAs. Cell Systems 14, 906–922.e6 (2023).

[141] Evgnt. evgnt/chrTT-seq: v0. Zenodo (2023).

[142] Cao, J. et al. High-throughput 5*^′^* UTR engineering for enhanced protein production in non-viral gene therapies. Nature Communications 12, 4138 (2021).

[143] Schlusser, N., González, A., Pandey, M. & Zavolan, M. Current limitations in predicting mRNA translation with deep learning models. Genome Biology 25, 227 (2024).

[144] Schlusser, N. TranslateLSTM. Zenodo (2024).

[145] Braunschweig, U. et al. Widespread intron retention in mammals functionally tunes transcriptomes. Genome Research 24, 1774–1786 (2014).

[146] Ghandi, M. et al. Next-generation characterization of the Cancer Cell Line Encyclopedia. Nature 569, 503–508 (2019).

[147] Anglada-Girotto, M. et al. Exon inclusion signatures enable accurate estimation of splicing factor activity. Nature Communications 17, 1994 (2026).

[148] Anglada Girotto, M. intermediate files. figshare (2026). Data accompanying Anglada-Girotto et al. 2026 (CCLE-INT.tsv.gz).

[149] Danaee, P. et al. bpRNA: large-scale automated annotation and analysis of RNA secondary structure. Nucleic Acids Research 46, 5381–5394 (2018).

[150] Singh, J., Hanson, J., Paliwal, K. & Zhou, Y. RNA secondary structure prediction using an ensemble of two-dimensional deep neural networks and transfer learning. Nature Communications 10, 5407 (2019).

[151] Sun, S., Wang, W., Peng, Z. & Yang, J. RNA inter-nucleotide 3D closeness prediction by deep residual neural networks. Bioinformatics 37, 1093–1098 (2021).

[152] Leontis, N. B. & Zirbel, C. L. in *Nonredundant 3D structure datasets for RNA knowledge extraction and benchmarking* (eds Leontis, N. & Westhof, E.) RNA 3D Structure Analysis and Prediction Nucleic Acids and Molecular Biology, 281–298 (Springer Berlin Heidelberg, 2012).

[153] Berman, H. M. et al. The Protein Data Bank. Nucleic Acids Research 28, 235–242 (2000).

[154] Gong, J., Xu, K., Ma, Z., Lu, Z. J. & Zhang, Q. C. A deep learning method for recovering missing signals in transcriptome-wide RNA structure profiles from probing experiments. Nature Machine Intelligence 3, 995–1006 (2021).

[155] Bogard, N., Linder, J., Rosenberg, A. B. & Seelig, G. A Deep Neural Network for Predicting and Engineering Alternative Polyadenylation. Cell 178, 91–106.e23 (2019).

[156] Sample, P. J. et al. Human 5’ UTR design and variant effect prediction from a massively parallel translation assay. Nature Biotechnology 37, 803–809 (2019).

[157] Fiannaca, A., La Rosa, M., La Paglia, L., Rizzo, R. & Urso, A. nRC: non-coding RNA classifier based on structural features. BioData Mining 10, 27 (2017).

[158] Kalvari, I. et al. Rfam 14: expanded coverage of metagenomic, viral and microRNA families. Nucleic Acids Research 49, D192–D200 (2021).

[159] Song, Z. et al. Attention-based multi-label neural networks for integrated prediction and interpretation of twelve widely occurring RNA modifications. Nature Communications 12, 4011 (2021).

[160] Angenent-Mari, N. M., Garruss, A. S., Soenksen, L. R., Church, G. & Collins, J. J. A deep learning approach to programmable RNA switches. Nature Communications 11, 5057 (2020).

[161] Chuai, G. et al. DeepCRISPR: optimized CRISPR guide RNA design by deep learning. Genome Biology 19, 80 (2018).

[162] Zhang, Y. et al. Multiple sequence alignment-based RNA language model and its application to structural inference. Nucleic Acids Research 52, e3–e3 (2024).

[163] Yang, Y. et al. Deciphering 3*^′^*UTR mediated gene regulation using interpretable deep representation learning. Advanced Science 11, 2407013 (2024).

[164] Sugimoto, Y. & Ratcliffe, P. J. Isoform-resolved mRNA profiling of ribosome load defines interplay of HIF and mTOR dysregulation in kidney cancer. Nature Structural & Molecular Biology 29, 871–880 (2022).

[165] Chu, Y. et al. Programmable RNA translation through deep learning-driven IRES discovery and de novo generation. Nature Machine Intelligence 8, 559–574 (2026).

[166] Weingarten-Gabbay, S. et al. Systematic discovery of cap-independent translation sequences in human and viral genomes. Science 351, aad4939 (2016).

[167] Uhl, M., Rabsch, D., Eggenhofer, F. & Backofen, R. Peakhood: individual site context extraction for CLIP-seq peak regions. Bioinformatics 38, 1139–1140 (2022).

[168] Yang, T.-H. et al. mirTarCLASH: a comprehensive miRNA target database based on chimeric read-based experiments. Database 2025, baaf023 (2025).

[169] Benegas, G., Eraslan, G. & Song, Y. S. Benchmarking DNA Sequence Models for Causal Regulatory Variant Prediction in Human Genetics. bioRxiv (2025). Preprint.

[170] Bohn, E., Lau, T. T. Y., Wagih, O., Masud, T. & Merico, D. A curated census of pathogenic and likely pathogenic UTR variants and evaluation of deep learning models for variant effect prediction. Frontiers in Molecular Biosciences 10, 1257550 (2023).

[171] Leppek, K. et al. Combinatorial optimization of mRNA structure, stability, and translation for RNA-based therapeutics. Nature Communications 13, 1536 (2022).

[172] Ietswaart, R. et al. Genome-wide quantification of RNA flow across subcellular compartments reveals determinants of the mammalian transcript life cycle. Molecular Cell 84, 2765–2784.e16 (2024).

[173] Fazal, F. M. et al. Atlas of subcellular RNA localization revealed by APEX-Seq. Cell 178, 473–490.e26 (2019).

[174] Barrett, T. et al. NCBI GEO: archive for functional genomics data sets—update. Nucleic Acids Research 41, D991–D995 (2013).

[175] Harrow, J. et al. GENCODE: the reference human genome annotation for the ENCODE project. Genome Research 22, 1760–1774 (2012).

[176] Virtanen, P. et al. SciPy 1.0: fundamental algorithms for scientific computing in Python. Nature Methods 17, 261–272 (2020).

