## Supplementary Information for "RNAProfile-Q: an RNA foundation model for post-transcriptional regulation"

*Corresponding author(s). E-mail(s): Brian.Parker@anu.edu.au; Jiayu.Wen@anu.edu.au;


#### Supplementary Note 1: Dataset construction

**Windows and evaluation tiles.** All windows lie on chromosomes 1–22 of hg38. Because the last window of each region is aligned to the region end, 19,279 of 101,493 training windows (19.0%), 4,261 of 23,533 validation windows (18.1%) and 2,887 of 15,269 test windows (18.9%) overlap their predecessor, by about 2 kb on average. Every position of every window is labelled for every eCLIP track. Evaluation uses fixed 8,192-nt tiles, taken per chromosome and strand without overlap, so each position on a strand is scored once.

**Structure probing.** The 40 structure tracks cover 11 cell lines or cell types, five conditions and, for one study, three subcellular compartments. Thirty-one tracks come from RASP v2.0[1]. The eight Corley et al. icSHAPE tracks[2] are of K562, HepG2, HeLa and HEK293T in vivo and in vitro; the DMS-TRAM-seq track[3,4] is DMS-MaPseq of U2OS in vivo. The Corley et al. per-transcript reactivities (mean of the available replicates) were projected to hg38 through RefSeq exon structures[5]. For DMS-TRAM-seq, per-base mutation rates were averaged over three replicates and only A and C positions were kept. Negative values, including those of sign-flipped PARS wherever V1 exceeds S1, were set to 0.

**Modification.** The $m^6A$ tracks come from GLORI[6–9], GLORI 3.0[10,11] and $m^6A$-SAC-seq[12,13], the $\Psi$ tracks from BID-seq[14–16] and the $m^5C$ tracks from UBS-seq[17] and mRNA bisulfite sequencing[18]. The arms used were untreated, wild-type, vehicle (DMSO), mock or control (shCtrl, siCtrl) arms. For the two GLORI series released as count matrices (GSE312511 and GSE344149), sites were called from pooled counts with a binomial test against the background conversion rate, Benjamini–Hochberg correction[19] and the GLORI-tools thresholds[6]. Every reported modification position had to carry the target base in hg38.

**APA.** The PolyASite 2.0 GRCh38 cluster table[20] holds 569,005 poly(A)-site clusters across 221 $3'$-end sequencing samples. Perturbation series, including their control arms, were left out, and (cell type or tissue, protocol) groups with fewer than 2,000 used clusters were not used.

**Splicing.** The 24 cell-line groups come from released, unperturbed human cell-line RNA-seq experiments of the ENCODE portal[21,22], including Roadmap Epigenomics experiments[23], without treatment or genetic modification and without an ERROR audit. Among (cell line, library type) groups with at least two such experiments, the first two experiments by accession with a GRCh38 alignment and reads of at least 50 nt were used. The 74 further groups comprise 53 tissue, 14 primary-cell and seven in-vitro-differentiated groups, of which 51 are total-RNA and 23 $poly(A)^+$ libraries; 27 of them are EN-TEx tissue groups[24]. Only primary, mapped, non-QC-failed reads with MAPQ 255 (unique STAR alignments) were used, and each junction read needed at least 8 aligned nucleotides on both sides of the junction.

**Ribo-seq.** Curation of the RiboSeq.org Data Portal[25] runs excluded drug-treated, knock-down, immunoprecipitation and proximity-labelling inputs, low-input libraries, library-method variants, and HA-tagged or ambiguous runs; it kept untreated runs and the control arms of knock-down and drug studies. A (cell type, translation inhibitor) track was formed if it had at least four curated runs or runs from at least two BioProjects, or if it was one of the HEK293, HEK293T, HeLa, K562 and HepG2 tracks. Each run then had to pass quality control on chromosome 1, computed on GENCODE v48 Ensembl-canonical coding sequences of at least 300 nt: more than 1,000 coding-sequence P-sites, a start-codon peak of at least 1.5-fold, signal after the stop codon at most 0.3 times that before it, and a dominant reading frame with at least 40% of coding-sequence P-sites; 319 runs passed.

**Supplementary Table 1**: **The 41 held-out tracks.** Held-out combinations: the RBP (or assay) and the cell are each trained, the combination is not; new RBPs: RBP absent from training in every cell. Right: own-label metrics of RNAProfile-Q on test chromosomes 3 and 8.

| Modality | Hold-out | Track | Id | Metric | Value | Metric | Value |
| --- | --- | --- | --- | --- | --- | --- | --- |
| eCLIP | held-out comb. | CSTF2T, K562 | 19 | profile $r$ | 0.208 | count $r$ | 0.356 |
| eCLIP | new RBP | DDX3X, HepG2 | 23 | profile $r$ | 0.214 | count $r$ | 0.498 |
| eCLIP | new RBP | DDX3X, K562 | 24 | profile $r$ | 0.210 | count $r$ | 0.446 |

*(continued)*

| Modality | Hold-out | Track | Id | Metric | Value | Metric | Value |
|---|---|---|---|---|---|---|---|
| eCLIP | held-out comb. | EFTUD2, HepG2 | 41 | profile $r$ | 0.202 | count $r$ | 0.607 |
| eCLIP | held-out comb. | FASTKD2, HepG2 | 52 | profile $r$ | 0.243 | count $r$ | 0.445 |
| eCLIP | held-out comb. | FUS, K562 | 60 | profile $r$ | 0.235 | count $r$ | 0.328 |
| eCLIP | held-out comb. | HNRNPA1, HepG2 | 75 | profile $r$ | 0.365 | count $r$ | 0.438 |
| eCLIP | held-out comb. | HNRNPL, K562 | 82 | profile $r$ | 0.321 | count $r$ | 0.254 |
| eCLIP | held-out comb. | IGF2BP1, HepG2 | 89 | profile $r$ | 0.251 | count $r$ | 0.455 |
| eCLIP | held-out comb. | LARP7, HepG2 | 100 | profile $r$ | 0.088 | count $r$ | 0.418 |
| eCLIP | held-out comb. | LIN28B, K562 | 103 | profile $r$ | 0.230 | count $r$ | 0.471 |
| eCLIP | new RBP | NCBP2, HepG2 | 110 | profile $r$ | 0.223 | count $r$ | 0.492 |
| eCLIP | new RBP | NCBP2, K562 | 111 | profile $r$ | 0.197 | count $r$ | 0.480 |
| eCLIP | held-out comb. | RBM15, K562 | 143 | profile $r$ | 0.320 | count $r$ | 0.506 |
| eCLIP | held-out comb. | RBM22, K562 | 145 | profile $r$ | 0.144 | count $r$ | 0.313 |
| eCLIP | held-out comb. | SRSF7, HepG2 | 171 | profile $r$ | 0.235 | count $r$ | 0.427 |
| eCLIP | new RBP | TAF15, HepG2 | 181 | profile $r$ | 0.221 | count $r$ | 0.378 |
| eCLIP | new RBP | TAF15, K562 | 182 | profile $r$ | 0.202 | count $r$ | 0.361 |
| eCLIP | held-out comb. | TBRG4, K562 | 185 | profile $r$ | 0.181 | count $r$ | 0.395 |
| eCLIP | held-out comb. | TIA1, K562 | 187 | profile $r$ | 0.148 | count $r$ | 0.454 |
| eCLIP | new RBP | TRA2A, HepG2 | 189 | profile $r$ | 0.199 | count $r$ | 0.463 |
| eCLIP | new RBP | TRA2A, K562 | 190 | profile $r$ | 0.223 | count $r$ | 0.529 |
| eCLIP | new RBP | U2AF1, HepG2 | 193 | profile $r$ | 0.305 | count $r$ | 0.472 |
| eCLIP | new RBP | U2AF1, K562 | 194 | profile $r$ | 0.216 | count $r$ | 0.511 |
| eCLIP | held-out comb. | UCHL5, HepG2 | 197 | profile $r$ | 0.396 | count $r$ | 0.508 |
| eCLIP | new RBP | UPF1, HepG2 | 199 | profile $r$ | 0.153 | count $r$ | 0.497 |
| eCLIP | new RBP | UPF1, K562 | 200 | profile $r$ | 0.201 | count $r$ | 0.468 |
| eCLIP | new RBP | UTP18, HepG2 | 201 | profile $r$ | 0.154 | count $r$ | 0.500 |
| eCLIP | new RBP | UTP18, K562 | 202 | profile $r$ | 0.147 | count $r$ | 0.482 |
| eCLIP | held-out comb. | WDR43, HepG2 | 205 | profile $r$ | 0.173 | count $r$ | 0.420 |
| eCLIP | new RBP | ZC3H11A, HepG2 | 216 | profile $r$ | 0.214 | count $r$ | 0.364 |
| eCLIP | new RBP | ZC3H11A, K562 | 217 | profile $r$ | 0.160 | count $r$ | 0.435 |
| Structure | held-out comb. | icSHAPE, HepG2, in_vivo (Sun 2021) | 464 | reactivity $r$ | 0.543 | | |
| Structure | held-out comb. | icSHAPE, K562, in_vitro (Chan 2021) | 468 | reactivity $r$ | 0.355 | | |
| Structure | held-out comb. | icSHAPE, K562, in_vitro (Corley 2020) | 471 | reactivity $r$ | 0.341 | | |
| Structure | held-out comb. | icSHAPE, HepG2, in_vivo (Corley 2020) | 472 | reactivity $r$ | 0.443 | | |
| Modification | held-out comb. | $m^6A$, $m^6A$-SAC-seq, HEK293, WT | 488 | AUPRC | 0.298 | stoich. $r$ | 0.230 |
| APA | held-out comb. | PAPERCLIP, HEK293 | 527 | count $r$ | 0.678 | profile $r$ | 0.454 |
| Splicing | held-out comb. | RNA-seq $poly(A)^+$, HepG2 | 609 | splice-site AUPRC | 0.909 | usage $r$ | 0.825 |
| Splicing | held-out comb. | RNA-seq total, HepG2 | 610 | splice-site AUPRC | 0.977 | usage $r$ | 0.666 |
| Ribo-seq | held-out comb. | K562, no inhibitor | 713 | count $r$ | 0.751 | profile $r$ | 0.294 |

Id: track index. SMInput tracks of held-out eCLIP experiments stay trained. The four structure tracks are two queries (Id 464 and 472; 468 and 471), each measured by two studies. Held-out $m^6A$ track on chromosome 9: AUPRC 0.298; iM6A[26] 0.091.

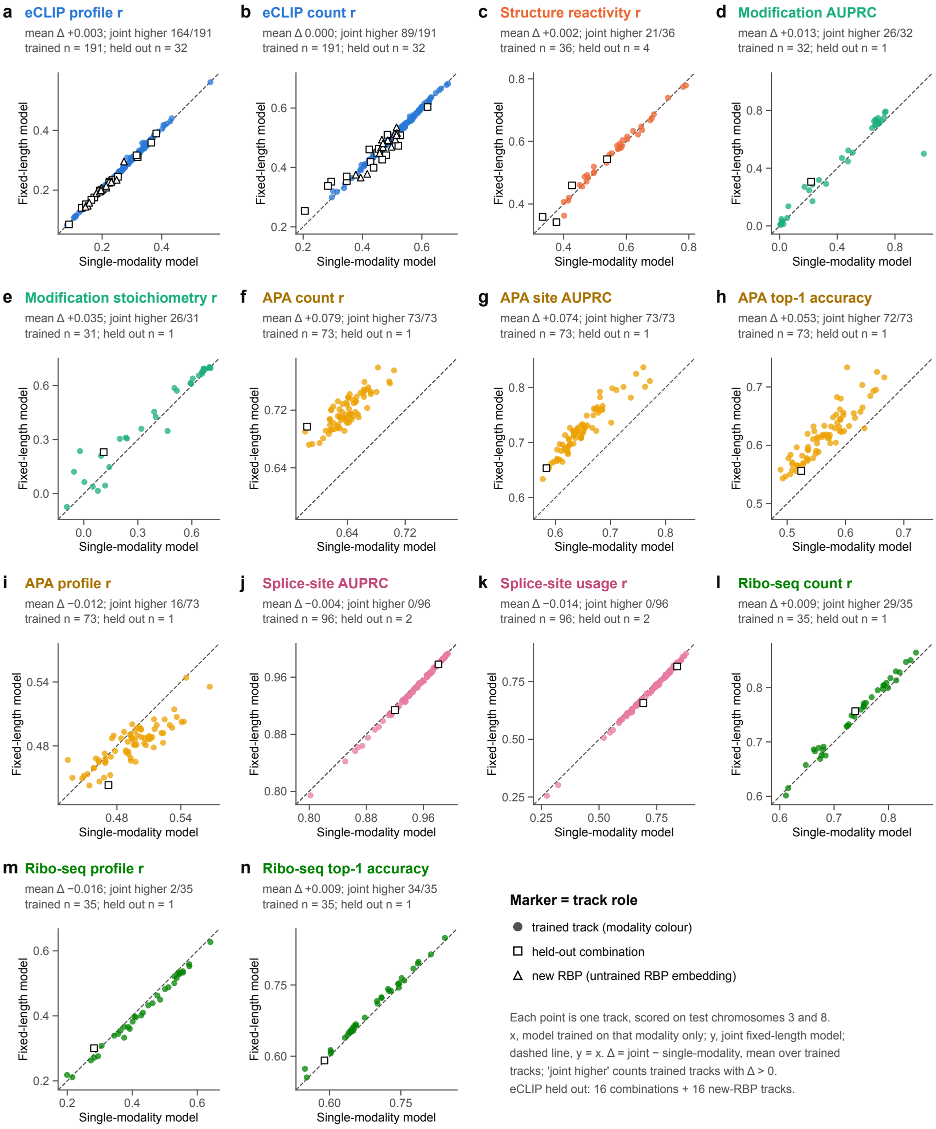


**Supplementary Fig. 1 Joint training lifts APA totals and site detection on every track and modification on most.** Test chromosomes 3 and 8; x, single-modality model; y, the joint fixed-length model, both trained on 4,096-nt windows; dashed line, $y = x$. Circles, trained; squares, held-out combinations; triangles, new RBPs. Above each panel: mean joint minus single-modality difference and wins over trained tracks. **a,b**, eCLIP profile and count $r$. **c**, Reactivity $r$. **d,e**, Modification AUPRC and stoichiometry $r$. **f–i**, APA count $r$, site AUPRC, top-1 accuracy and profile $r$. **j,k**, Splice-site AUPRC and splice-site usage $r$. **l–n**, Ribo-seq count $r$, profile $r$ and top-1 accuracy.

**Supplementary Table 2 Own-label means and joint-versus-single-modality contrasts on test chromosomes 3 and 8 and on validation chromosomes 2 and 16.** Trained tracks; bottom rows, the 16 held-out eCLIP combinations. Chromosomes 3 and 8: 7,468 tiles; 2 and 16: 8,612 tiles (8,192 nt).

| | | | Joint − single-modality | |
|---|---|---|---|---|
| Metric | Chr. | RNAProfile-Q mean | $\Delta$ | Wins |
| eCLIP profile $r$ | 3, 8 | 0.260 | +0.003 | 164:27 |
| | 2, 16 | 0.272 | +0.003 | 182:9 |
| eCLIP count $r$ | 3, 8 | 0.494 | 0.000 | 89:102 |
| | 2, 16 | 0.490 | +0.004 | 155:36 |
| Reactivity $r$ | 3, 8 | 0.567 | +0.002 | 21:15 |
| | 2, 16 | 0.577 | +0.005 | 23:13 |
| $m^6A$ AUPRC | 3, 8 | 0.602 | +0.034 | 19:2 |
| | 2, 16 | 0.589 | +0.035 | 18:3 |
| Modification stoich. $r$ | 3, 8 | 0.430 | +0.035 | 26:5 |
| | 2, 16 | 0.452 | +0.023 | 21:11 |
| APA count $r$ | 3, 8 | 0.704 | +0.079 | 73:0 |
| | 2, 16 | 0.725 | +0.071 | 73:0 |
| APA profile $r$ | 3, 8 | 0.478 | −0.012 | 16:57 |
| | 2, 16 | 0.504 | +0.010 | 61:12 |
| APA site AUPRC | 3, 8 | 0.713 | +0.074 | 73:0 |
| | 2, 16 | 0.723 | +0.061 | 73:0 |
| Splice-site AUPRC | 3, 8 | 0.949 | −0.004 | 0:96 |
| | 2, 16 | 0.950 | −0.005 | 0:96 |
| Splice-site usage $r$ | 3, 8 | 0.716 | −0.014 | 0:96 |
| | 2, 16 | 0.703 | −0.019 | 0:96 |
| Ribo-seq count $r$ | 3, 8 | 0.753 | +0.009 | 29:6 |
| | 2, 16 | 0.740 | +0.007 | 30:5 |
| Ribo-seq profile $r$ | 3, 8 | 0.423 | −0.016 | 2:33 |
| | 2, 16 | 0.417 | −0.017 | 2:33 |
| Held-out eCLIP profile $r$ | 3, 8 | 0.234 | | |
| | 2, 16 | 0.247 | | |
| Held-out eCLIP count $r$ | 3, 8 | 0.425 | | |
| | 2, 16 | 0.461 | | |

Joint − single-modality: the fixed-length joint model against the single-modality model of the row's modality, both trained on 4,096-nt windows; $\Delta$, mean of the per-track differences over the tracks both models score; Wins, tracks on which the joint : the single-modality model is higher.

**Supplementary Table 3 Joint training improves APA and modification prediction over single-modality training.** The fixed-length joint model (six modalities) against the model trained on that modality alone (same initialisation, RTD and 4,096-nt windows). Modification rows pool all 32 trained tracks ($m^6A$, $\Psi$, $m^5C$) except the $m^6A$ row (21 tracks).

| | | | | Test chr3+8 | | | | chr9 | | | |
|---|---|---|---|---|---|---|---|---|---|---|---|
| Modality | Metric | Tracks | $n$ | Joint | Single | $\Delta$ | Wins | Joint | Single | $\Delta$ | Wins |
| eCLIP | profile $r$ | trained | 191 | **0.255** | 0.252 | +0.003 | 164:27 | **0.254** | 0.251 | +0.003 | 169:22 |
| eCLIP | profile $r$ | held-out comb. | 16 | **0.229** | 0.228 | +0.001 | 10:6 | **0.231** | 0.229 | +0.001 | 11:5 |
| eCLIP | profile $r$ | new RBP | 16 | **0.200** | 0.197 | +0.003 | 11:5 | **0.198** | 0.194 | +0.003 | 12:4 |
| eCLIP | count $r$ | trained | 191 | **0.499** | **0.499** | 0.000 | 89:102 | 0.496 | **0.499** | −0.003 | 52:139 |
| eCLIP | count $r$ | held-out comb. | 16 | **0.426** | 0.423 | +0.003 | 8:8 | **0.456** | 0.455 | +0.002 | 7:9 |
| eCLIP | count $r$ | new RBP | 16 | 0.469 | **0.472** | −0.003 | 6:10 | 0.447 | **0.452** | −0.005 | 7:9 |
| Structure | reactivity $r$ | trained | 36 | **0.565** | 0.563 | +0.002 | 21:15 | **0.577** | 0.570 | +0.006 | 25:11 |
| Structure | reactivity $r$ | held-out comb. | 4 | **0.426** | 0.419 | +0.007 | 3:1 | **0.431** | 0.423 | +0.008 | 3:1 |
| Modification | AUPRC | trained | 32 | **0.433** | 0.420 | +0.013 | 26:6 | **0.418** | 0.405 | +0.013 | 28:4 |
| Modification | AUPRC | held-out comb. | 1 | **0.306** | 0.218 | +0.088 | 1:0 | **0.306** | 0.217 | +0.089 | 1:0 |
| Modification ($m^6A$) | AUPRC | trained | 21 | **0.586** | 0.552 | +0.034 | 19:2 | **0.605** | 0.567 | +0.038 | 20:1 |
| Modification | stoich. $r$ | trained | 31 | **0.426** | 0.390 | +0.035 | 26:5 | **0.441** | 0.332 | +0.109 | 20:12 |
| Modification | stoich. $r$ | held-out comb. | 1 | **0.231** | 0.110 | +0.120 | 1:0 | **0.214** | 0.132 | +0.082 | 1:0 |
| APA | count $r$ | trained | 73 | **0.719** | 0.640 | +0.079 | 73:0 | **0.716** | 0.633 | +0.083 | 73:0 |
| APA | count $r$ | held-out comb. | 1 | **0.697** | 0.584 | +0.113 | 1:0 | **0.689** | 0.577 | +0.111 | 1:0 |
| APA | site AUPRC | trained | 73 | **0.723** | 0.649 | +0.074 | 73:0 | **0.730** | 0.656 | +0.074 | 73:0 |
| APA | site AUPRC | held-out comb. | 1 | **0.654** | 0.584 | +0.070 | 1:0 | **0.677** | 0.613 | +0.064 | 1:0 |
| APA | top-1 acc. | trained | 73 | **0.618** | 0.565 | +0.053 | 72:1 | **0.652** | 0.613 | +0.040 | 66:4 |
| APA | top-1 acc. | held-out comb. | 1 | **0.556** | 0.524 | +0.032 | 1:0 | **0.593** | 0.562 | +0.032 | 1:0 |
| APA | profile $r$ | trained | 73 | 0.482 | **0.494** | −0.012 | 16:57 | 0.459 | **0.476** | −0.017 | 13:60 |
| APA | profile $r$ | held-out comb. | 1 | 0.443 | **0.472** | −0.029 | 0:1 | 0.406 | **0.438** | −0.032 | 0:1 |
| Splicing | site AUPRC | trained | 96 | 0.949 | **0.953** | −0.004 | 0:96 | 0.951 | **0.955** | −0.004 | 0:96 |
| Splicing | site AUPRC | held-out comb. | 2 | 0.946 | **0.951** | −0.005 | 0:2 | 0.950 | **0.955** | −0.005 | 0:2 |
| Splicing | usage $r$ | trained | 96 | 0.714 | **0.728** | −0.014 | 0:96 | 0.709 | **0.733** | −0.024 | 0:96 |
| Splicing | usage $r$ | held-out comb. | 2 | 0.736 | **0.765** | −0.029 | 0:2 | 0.728 | **0.768** | −0.040 | 0:2 |
| Ribo-seq | count $r$ | trained | 35 | **0.751** | 0.742 | +0.009 | 29:6 | **0.732** | 0.718 | +0.014 | 32:3 |
| Ribo-seq | count $r$ | held-out comb. | 1 | **0.757** | 0.739 | +0.018 | 1:0 | **0.703** | 0.682 | +0.021 | 1:0 |
| Ribo-seq | profile $r$ | trained | 35 | 0.420 | **0.436** | −0.016 | 2:33 | 0.404 | **0.421** | −0.017 | 1:34 |
| Ribo-seq | profile $r$ | held-out comb. | 1 | **0.301** | 0.282 | +0.018 | 1:0 | **0.267** | 0.254 | +0.012 | 1:0 |
| Ribo-seq | top-1 acc. | trained | 35 | **0.695** | 0.686 | +0.009 | 34:1 | **0.711** | 0.707 | +0.004 | 25:10 |
| Ribo-seq | top-1 acc. | held-out comb. | 1 | **0.591** | 0.589 | +0.002 | 1:0 | **0.633** | 0.616 | +0.018 | 1:0 |

Bold: best mean in each split. $\Delta$ = joint − single-modality model, mean over tracks scored by both. Wins = tracks on which the joint : the single-modality model is higher. $n$: tracks on the test chromosomes (on chr9 one modification track differs). Test: chromosomes 3 and 8; chr9: validation chromosome 9.

**Supplementary Table 4 RNAProfile-Q against specialist models on identical tiles and labels.** Mean over trained tracks of RNAProfile-Q (applied with 4,096-nt and with 1,024-nt windows), the single-modality model and each specialist (in brackets: share of tracks above RNAProfile-Q with 4,096-nt windows), with query variants. Bold: best of RNAProfile-Q with 4,096-nt windows and the specialists in the row.

| | | | RNAProfile-Q | | | Specialists (share of tracks above RNAProfile-Q) | | | Query variants[b] | | |
| --- | --- | --- | --- | --- | --- | --- | --- | --- | --- | --- | --- |
| Metric | Split | $n$ | 4,096-nt windows | 1,024-nt windows | Single-modality[c] | 1 | 2 | 3 | Per cell | Null cell | All-track mean |
| *Splicing* | | | | | | *SpliceAI* | *Pangolin* | *AlphaGenome* | | | |
| site AUPRC | test | 96 | 0.949 | 0.946 | 0.953 | 0.953 (72%) | 0.957 (100%) | **0.965** (100%) | 0.949 | 0.948 | 0.948 |
| usage $r$ | test | 96 | 0.716 | 0.701 | 0.728 | 0.655 (1%) | 0.752 (91%) | **0.771** (89%) | 0.716 | 0.701 | 0.709 |
| *APA* | | | | | | *APARENT2* | *Borzoi* | *AlphaGenome* | | | |
| count $r$ | test | 73 | **0.704** | 0.582 | 0.640 | −0.081 (0%)[a] | 0.349 (0%) | 0.365 (0%) | 0.704 | 0.704 | 0.702 |
| site AUPRC | test | 73 | **0.713** | 0.570 | 0.649 | 0.134 (0%) | 0.397 (0%) | 0.381 (0%) | 0.713 | 0.712 | 0.713 |
| top-1 acc. | test | 73 | **0.625** | 0.539 | 0.565 | 0.163 (0%) | 0.167 (0%) | 0.260 (0%) | 0.624 | 0.619 | 0.619 |
| profile $r$ | test | 73 | **0.478** | 0.436 | 0.494 | 0.052 (0%) | 0.033 (0%) | 0.045 (0%) | 0.478 | 0.479 | 0.477 |
| *Modification ($m^6A$ tracks)* | | | | | | *iM6A* | | | | | |
| AUPRC | chr9 | 21 | **0.605** | 0.586 | 0.567 | 0.261 (0%) | | | 0.606 | 0.605 | 0.560 |
| stoich. $r$ | chr9 | 21 | **0.562** | 0.556 | 0.541 | 0.355 (0%) | | | 0.562 | 0.564 | 0.570 |

[a] APARENT2 predicts isoform usage around a poly(A) signal and has no read-count output; its count $r$ uses the log of summed cleavage over the tile as strength.

[b] RNAProfile-Q with 4,096-nt windows and three queries: per cell, the normal query; null cell, the cell field set to the null token; all-track mean, mean prediction over all trained tracks of the modality (cell-agnostic, like the specialists). Per-cell values differ from the 4,096-nt column in the third decimal.

[c] The model trained on that modality alone with 4,096-nt windows, a control of the fixed-length joint model; the matched joint-versus-single comparison is in Supplementary Table 3.

One set of 8,192-nt tiles and per-track labels for all models. Modification: chromosome-9 tiles, which iM6A's human models did not see in training[26]; the 21 trained $m^6A$ tracks.

**Supplementary Table 5 Paired bootstrap intervals for the zero-shot splice-variant score of RNAProfile-Q.** Score of RNAProfile-Q (as in Supplementary Table 6) and its paired differences to the distance-only score and to three specialist splicing scores, each with its 95% interval. $^\dagger$: the interval excludes 0.

| | | RNAProfile-Q minus | | | |
|---|---|---|---|---|---|
| Set and metric | RNAProfile-Q (95% interval) | Distance only | SpliceAI | Pangolin | AlphaGenome |
| *MutSpliceDB, all variants* | | | | | |
| AUROC | 0.990<br>[0.983, 0.995] | $-0.004^\dagger$<br>[−0.010, −0.0003] | $+0.019^\dagger$<br>[0.006, 0.032] | −0.002<br>[−0.008, 0.002] | $-0.006^\dagger$<br>[−0.012, −0.002] |
| AUPRC | 0.962<br>[0.946, 0.976] | +0.002<br>[−0.014, 0.018] | +0.016<br>[−0.003, 0.036] | −0.011<br>[−0.025, 0.001] | −0.009<br>[−0.024, 0.006] |
| *MutSpliceDB, within 2 nt* | | | | | |
| AUROC | 0.948<br>[0.915, 0.976] | +0.031<br>[−0.002, 0.062] | +0.004<br>[−0.026, 0.030] | −0.016<br>[−0.039, 0.002] | −0.008<br>[−0.034, 0.014] |
| AUPRC | 0.984<br>[0.972, 0.994] | $+0.015^\dagger$<br>[0.001, 0.028] | +0.001<br>[−0.012, 0.012] | −0.005<br>[−0.016, 0.003] | +0.001<br>[−0.013, 0.013] |
| *SpliceBench, six-gene average* | | | | | |
| AUROC | 0.837<br>[0.819, 0.854] | $+0.055^\dagger$<br>[0.031, 0.080] | $-0.021^\dagger$<br>[−0.040, −0.003] | +0.001<br>[−0.023, 0.025] | $-0.046^\dagger$<br>[−0.063, −0.029] |
| AUPRC | 0.782<br>[0.754, 0.812] | $+0.059^\dagger$<br>[0.027, 0.091] | $-0.073^\dagger$<br>[−0.098, −0.047] | $-0.061^\dagger$<br>[−0.093, −0.030] | $-0.110^\dagger$<br>[−0.135, −0.084] |
| *SpliceBench, pooled* | | | | | |
| AUROC | 0.779<br>[0.763, 0.796] | $+0.104^\dagger$<br>[0.085, 0.122] | −0.004<br>[−0.018, 0.010] | −0.007<br>[−0.025, 0.010] | $-0.046^\dagger$<br>[−0.058, −0.033] |
| AUPRC | 0.686<br>[0.661, 0.711] | $+0.107^\dagger$<br>[0.085, 0.128] | −0.011<br>[−0.028, 0.006] | $-0.025^\dagger$<br>[−0.043, −0.007] | $-0.043^\dagger$<br>[−0.057, −0.028] |

RNAProfile-Q point values as printed in Supplementary Table 6 and Table 2. Intervals as in Methods. Within 2 nt: variants at most 2 nt from an annotated splice site. SpliceAI, Pangolin and AlphaGenome (merged splicing score): specialist variant scores.

**Supplementary Table 6 Zero-shot and specialist splice-variant scores against a score that uses only the position of the variant.** Top: MutSpliceDB positives against gnomAD variants, all variants and by distance to the nearest annotated splice site; column heads give $n$ (positives). Bottom: SpliceBench, pooled over the six genes, per gene and as the six-gene average (unweighted mean of the per-gene values).

| Score | All variants<br>2,898 (425) | Within 2 nt<br>500 (411) | 3–50 nt<br>2,389 (14) | Test chr. 3, 8<br>232 (31) | AUPRC with distance[a] |
|---|---|---|---|---|---|
| Chance AUPRC | 0.147 | 0.822 | 0.006 | 0.134 | 0.147 |
| *MutSpliceDB against gnomAD; AUROC / AUPRC* | | | | | |
| Distance only | **0.994** / 0.960 | 0.917 / 0.969 | **0.938** / 0.149 | **1.000** / 0.994 | 0.955 |
| RNAProfile-Q | 0.990 / 0.962 | 0.948 / 0.984 | 0.928 / 0.372 | 0.998 / 0.988 | 0.975 |
| Splicing-only | 0.987 / 0.954 | 0.934 / 0.979 | 0.918 / 0.376 | 0.999 / 0.993 | 0.975 |
| RNAElectra | 0.542 / 0.161 | 0.447 / 0.789 | 0.615 / 0.009 | 0.630 / 0.178 | 0.959 |
| SpliceAI | 0.971 / 0.946 | 0.944 / 0.983 | 0.909 / 0.285 | 0.868 / 0.826 | 0.977 |
| Pangolin | 0.992 / **0.973** | **0.964** / **0.989** | 0.937 / **0.425** | 0.999 / **0.995** | **0.980** |

| | | | AUROC | | AUPRC | |
|---|---|---|---|---|---|---|
| Set | $n$ | Positives | Distance only | RNAProfile-Q | Distance only | RNAProfile-Q |
| *SpliceBench; RNAProfile-Q at the central 101 nt, as in Table 2* | | | | | | |
| Pooled | 3,912 | 1,060 | 0.676 | **0.779** | 0.579 | **0.686** |
| BRCA1 | 1,386 | 223 | 0.928 | **0.976** | 0.791 | **0.900** |
| FAS | 189 | 115 | 0.493 | **0.599** | 0.628 | **0.733** |
| MLH1 | 296 | 160 | 0.936 | **0.958** | 0.939 | **0.973** |
| MST1R | 598 | 409 | 0.540 | **0.704** | 0.742 | **0.845** |
| POU1F1 | 941 | 96 | 0.820 | **0.858** | 0.393 | **0.521** |
| WT1 | 502 | 57 | **0.972** | 0.925 | **0.846** | 0.722 |
| Six-gene average | | | 0.781 | **0.837** | 0.723 | **0.782** |

RNAProfile-Q, Splicing-only and RNAElectra: zero-shot variant score (cosine distance between reference and alternative embeddings, as in Table 2); Splicing-only: the single-modality encoder trained on splicing tracks only (Supplementary Table 7); SpliceAI and Pangolin: specialist variant scores. Distance only: minus the distance in nucleotides to the nearest intron-edge dinucleotide (the two intronic nucleotides at each exon–intron junction of GENCODE v44 basic transcripts; same strand for MutSpliceDB, either strand for SpliceBench). Within 2 nt: variants at most 2 nt from an annotated splice site; test chr. 3, 8: the test chromosomes of our models. Chance AUPRC: fraction of positives. Bold: best value in the column (top) and higher value of the two scores in the row and metric (bottom). Paired bootstrap intervals: Supplementary Table 5. [a]Out-of-fold AUPRC of a logistic regression (five stratified folds) on $\log(1 + \text{distance})$, an indicator for distance $\leq 2$ nt and the score; Distance only: the two distance predictors alone.

**Supplementary Table 7 The RNA-processing capability of RNAProfile-Q comes from the functional labels.** Each control changes one design choice of the fixed-length model (Methods): label-free pretraining keeps the windows but drops the labels, a single-modality encoder keeps one modality, and random initialisation replaces the RNAElectra weights; the last row is RNAProfile-Q. Columns: frozen probes and zero-shot variant scores (Table 2); bold, best value in the column.

| | RNA-processing read-outs | | | | | | | Sequence class | |
|---|---|---|---|---|---|---|---|---|---|
| Model | MSDB AUPRC | SB pooled | SB six-gene | SS donor | SS acc. | IR AUROC | Gen. region | RNA fam. | ncRNA sub. |
| RNAElectra | 0.161 | 0.506 | 0.530 | 0.829 | 0.833 | 0.807 | 0.907 | **0.937** | **0.979** |
| Label-free pretraining | 0.649 | 0.650 | 0.613 | 0.855 | 0.853 | 0.846 | 0.901 | 0.922 | 0.950 |
| eCLIP-only | 0.787 | 0.689 | 0.764 | 0.920 | 0.908 | 0.871 | 0.910 | 0.914 | 0.972 |
| Structure-only | 0.580 | 0.668 | 0.615 | 0.866 | 0.855 | 0.821 | 0.912 | 0.914 | 0.969 |
| Modification-only | 0.664 | 0.667 | 0.635 | 0.885 | 0.887 | 0.849 | 0.912 | 0.929 | 0.964 |
| APA-only | 0.605 | 0.644 | 0.624 | 0.874 | 0.873 | 0.846 | 0.915 | 0.923 | 0.950 |
| Splicing-only | 0.954 | 0.770 | 0.817 | 0.923 | 0.923 | **0.893** | 0.918 | 0.928 | 0.961 |
| Ribo-seq-only | 0.889 | 0.725 | 0.789 | 0.906 | 0.907 | 0.891 | 0.921 | 0.929 | 0.963 |
| Random initialisation | 0.949 | 0.677 | 0.806 | 0.922 | 0.923 | 0.859 | 0.929 | 0.892 | 0.920 |
| Fixed length | 0.950 | 0.735 | 0.811 | 0.926 | 0.925 | 0.872 | 0.932 | 0.919 | 0.962 |
| RNAProfile-Q | **0.962** | **0.779** | **0.837** | **0.939** | **0.938** | 0.885 | **0.935** | 0.918 | 0.961 |

Single-modality encoders and label-free pretraining start from RNAElectra and keep RTD; the controls and the fixed-length model are trained on 4,096-nt windows. MSDB: MutSpliceDB zero-shot AUPRC; SB: SpliceBench zero-shot AUROC, pooled and as the six-gene average; SS donor, SS acc.: splice-site probe AUPRC; IR: intron retention; Gen. region, RNA fam., ncRNA sub.: genomic-region, RNA-family and ncRNA sub-family accuracy. Probes embed sequences in 1,024-nt chunks.

**Supplementary Table 8 On all 16 held-out eCLIP combinations the composed query predicts window totals more accurately than the same query without its cell factor (count $r$, mean gain 0.090).** Mean own-label metric over held-out tracks on test chromosomes 3 and 8 for the composed query of RNAProfile-Q and four controls built from trained queries of the same model; bold, best mean in the row. The continuation gives the win counts of the composed query over each control.

| Modality | Metric | $n$ | Composed | Null cell | Sibling mean | Sibling ensemble | Best sibling (oracle) |
|---|---|---|---|---|---|---|---|
| eCLIP | profile $r^{\mathrm{p}}$ | 16 | **0.234** | 0.228 | 0.227 | 0.227 | 0.227 |
| | count $r$ | 16 | **0.425** | 0.335 | 0.329 | 0.329 | 0.329 |
| Structure | reactivity $r^{\mathrm{p}}$ | 4 | 0.420 | 0.418 | 0.404 | 0.425 | **0.446** |
| Modification | $\mathrm{AUPRC}^{\mathrm{p}}$ | 1 | **0.298** | 0.294 | 0.292 | 0.296 | 0.293 |
| | stoich. $r$ | 1 | 0.230 | 0.233 | 0.224 | 0.227 | **0.246** |
| APA | profile $r^{\mathrm{p}}$ | 1 | **0.454** | **0.454** | 0.451 | 0.451 | 0.451 |
| | count $r$ | 1 | 0.678 | **0.679** | 0.678 | 0.678 | 0.678 |
| | site AUPRC | 1 | 0.645 | **0.648** | 0.644 | 0.644 | 0.644 |
| | top-1 acc. | 1 | **0.562** | 0.555 | 0.552 | 0.552 | 0.552 |
| Splicing | site $\mathrm{AUPRC}^{\mathrm{p}}$ | 2 | 0.943 | 0.944 | 0.943 | 0.943 | **0.946** |
| | usage $r$ | 2 | 0.745 | 0.744 | 0.744 | 0.750 | **0.757** |
| Ribo-seq | profile $r^{\mathrm{p}}$ | 1 | 0.294 | 0.286 | 0.236 | 0.271 | **0.301** |
| | count $r$ | 1 | 0.751 | 0.746 | 0.736 | 0.743 | **0.754** |
| | top-1 acc. | 1 | 0.584 | 0.588 | 0.586 | 0.589 | **0.594** |

**Supplementary Table 8 Composed query and query controls on the held-out tracks (continued).** Win counts of the composed query over each control.

| | | | Null cell | | Sibling mean | | Sibling ensemble | | Best sibling (oracle) | |
|---|---|---|---|---|---|---|---|---|---|---|
| Modality | Metric | $n$ | Wins | W/T/L | Wins | W/T/L | Wins | W/T/L | Wins | W/T/L |
| eCLIP | profile $r$[p] | 16 | 14/16 | 3/13/0 | 13/16 | 5/11/0 | 13/16 | 5/11/0 | 13/16 | 5/11/0 |
| | count $r$ | 16 | 16/16 | 16/0/0 | 16/16 | 16/0/0 | 16/16 | 16/0/0 | 16/16 | 16/0/0 |
| Structure | reactivity $r$[p] | 4 | 2/4 | 2/0/2 | 2/4 | 2/0/2 | 2/4 | 2/0/2 | 2/4 | 1/1/2 |
| Modification | AUPRC[p] | 1 | 1/1 | 0/1/0 | 1/1 | 0/1/0 | 1/1 | 0/1/0 | 1/1 | 0/1/0 |
| | stoich. $r$ | 1 | 0/1 | 0/1/0 | 1/1 | 0/1/0 | 1/1 | 0/1/0 | 0/1 | 0/0/1 |
| APA | profile $r$[p] | 1 | 1/1 | 0/1/0 | 1/1 | 0/1/0 | 1/1 | 0/1/0 | 1/1 | 0/1/0 |
| | count $r$ | 1 | 0/1 | 0/1/0 | 0/1 | 0/1/0 | 0/1 | 0/1/0 | 0/1 | 0/1/0 |
| | site AUPRC | 1 | 0/1 | 0/1/0 | 1/1 | 0/1/0 | 1/1 | 0/1/0 | 1/1 | 0/1/0 |
| | top-1 acc. | 1 | 1/1 | 0/1/0 | 1/1 | 0/1/0 | 1/1 | 0/1/0 | 1/1 | 0/1/0 |
| Splicing | site AUPRC[p] | 2 | 0/2 | 0/2/0 | 1/2 | 0/2/0 | 1/2 | 0/2/0 | 0/2 | 0/2/0 |
| | usage $r$ | 2 | 2/2 | 0/2/0 | 2/2 | 0/2/0 | 0/2 | 0/2/0 | 0/2 | 0/1/1 |
| Ribo-seq | profile $r$[p] | 1 | 1/1 | 0/1/0 | 1/1 | 1/0/0 | 1/1 | 1/0/0 | 0/1 | 0/1/0 |
| | count $r$ | 1 | 1/1 | 0/1/0 | 1/1 | 1/0/0 | 1/1 | 0/1/0 | 0/1 | 0/1/0 |
| | top-1 acc. | 1 | 0/1 | 0/1/0 | 0/1 | 0/1/0 | 0/1 | 0/1/0 | 0/1 | 0/0/1 |
| All held-out tracks, primary metric[p] | | 25 | 19/25 | 5/18/2 | 19/25 | 8/15/2 | 19/25 | 8/15/2 | 17/25 | 6/17/2 |

Composed: the held-out track's composed query. Null cell: same query with the cell factor set to the null token. Sibling: the trained tracks with the same RBP (or assay, condition and compartment) in another cell; sibling mean: mean of their scores; sibling ensemble: score of the mean of their predictions; best sibling: the sibling with the highest score on these tiles (an optimistic oracle). Wins: tracks on which the composed query is higher (raw count / tracks). W/T/L: wins, ties and losses with a tie band of $|\Delta| \leq 0.01$. [p]Primary metric of the modality; the bottom row pools all held-out tracks on it. eCLIP has one sibling per track, so the three sibling controls coincide. Non-eCLIP rows are single tracks or means over up to four tracks (Supplementary Table 1). Metrics as in Supplementary Table 9.

**Supplementary Table 9 The composed query predicts held-out combinations and new RBPs, for which a fixed per-track head has no trained output.** Fixed head, free-query head and composed query, each trained on 4,096-nt windows (the composed-query model is the fixed-length model); mean own-label metric over tracks on test chromosomes 3 and 8 (8,192-nt tiles), $n$ tracks per mean, bold the best of the three in each group. Held-out eCLIP combinations, profile $r$: the composed query is higher than the free-query head on 13 of 16 (two-sided Wilcoxon signed-rank $P = 0.0027$).

| | | Trained tracks | | | | Held-out combinations | | | | New RBPs | | | |
|---|---|---|---|---|---|---|---|---|---|---|---|---|---|
| Modality | Metric | $n$ | Fixed | Free | Comp. | $n$ | Fixed | Free | Comp. | $n$ | Fixed | Free | Comp. |
| eCLIP | profile $r$ | 191 | 0.254 | **0.255** | **0.255** | 16 | 0.000 | 0.195 | **0.229** | 16 | −0.015 | 0.198 | **0.200** |
| eCLIP | count $r$ | 191 | 0.491 | 0.490 | **0.499** | 16 | 0.071 | **0.449** | 0.426 | 16 | 0.055 | 0.451 | **0.469** |
| Structure | reactivity $r$ | 36 | 0.585 | **0.593** | 0.565 | 4 | 0.011 | 0.393 | **0.426** | – | – | – | – |
| Modification | AUPRC | 32 | **0.448** | 0.432 | 0.433 | 1[1] | 0.001 | 0.196 | **0.306** | – | – | – | – |
| Modification | stoich. $r$ | 31 | 0.404 | 0.424 | **0.426** | 1[1] | −0.126 | 0.188 | **0.231** | – | – | – | – |
| APA | count $r$ | 73 | **0.732** | 0.730 | 0.719 | 1[1] | −0.073 | 0.694 | **0.697** | – | – | – | – |
| APA | site AUPRC | 73 | **0.726** | 0.724 | 0.723 | 1[1] | 0.217 | **0.657** | 0.654 | – | – | – | – |
| APA | profile $r$ | 73 | 0.469 | 0.476 | **0.482** | 1[1] | −0.001 | 0.432 | **0.443** | – | – | – | – |
| Splicing | site AUPRC | 96 | 0.948 | 0.948 | **0.949** | 2 | 0.001 | 0.944 | **0.946** | – | – | – | – |
| Splicing | usage $r$ | 96 | 0.709 | **0.716** | 0.714 | 2 | −0.326 | **0.744** | 0.736 | – | – | – | – |
| Ribo-seq | count $r$ | 35 | 0.755 | **0.757** | 0.751 | 1[1] | 0.569 | 0.748 | **0.757** | – | – | – | – |
| Ribo-seq | profile $r$ | 35 | 0.417 | **0.426** | 0.420 | 1[1] | 0.032 | 0.292 | **0.301** | – | – | – | – |

[1] Single held-out track: the value of one track, not a mean.

Comp.: composed query. Fixed: fixed head, one output vector per track; Free: free-query head, one learned query vector per track. For held-out tracks the fixed head's output and the free-query head's query are untrained (Methods): these columns give the level reached without track-specific information. New RBPs use an untrained RBP embedding in the composed query. Modification rows pool the 32 trained tracks ($m^6A$, $\Psi$, $m^5C$); 31 of them have a stoichiometry label. Profile $r$: mean per-tile Pearson $r$; count $r$: Pearson $r$ of log window totals; site AUPRC: APA, windows containing a used poly(A) site; splicing, splice-site positions; usage $r$: predicted versus observed splice-site usage; stoich. $r$: stoichiometry $r$.

### References


[1] Mu, K., Fei, Y., Xu, Y. & Zhang, Q. C. RASP v2.0: an updated atlas for RNA structure probing data. *Nucleic Acids Research* **53**, D211–D219 (2025).

[2] Corley, M. *et al.* Footprinting SHAPE-eCLIP reveals transcriptome-wide hydrogen bonds at RNA-Protein interfaces. *Molecular Cell* **80**, 903–914.e8 (2020).

[3] Farenhem, K., Whitfield, T. W., Chouloute, A. & Jain, A. Transcriptome-wide RNA accessibility mapping reveals structured RNA elements and pervasive conformational rearrangements under stress. *bioRxiv* (2025).

[4] Farenhem, K. Human RNA MaP mutational profiles. Zenodo (2025).

[5] O'Leary, N. A. *et al.* Reference sequence (RefSeq) database at NCBI: current status, taxonomic expansion, and functional annotation. *Nucleic Acids Research* **44**, D733–D745 (2016).

[6] Liu, C. *et al.* Absolute quantification of single-base m6A methylation in the mammalian transcriptome using GLORI. *Nature Biotechnology* **41**, 355–366 (2023).

[7] Dai, L. *et al.* Single-base-resolution m6A profiling by GLORI-seq following acute FAM50A degradation in HepG2 cells. NCBI Gene Expression Omnibus, accession GSE344149 (2026). URL https://www.ncbi.nlm.nih.gov/geo/query/acc.cgi?acc=GSE344149.

[8] Fischl, H. *et al.* Inhibition of METTL3 by STC-15 induces RNA misprocessing that results in dsRNA formation and activates innate immunity. *bioRxiv* (2025).

[9] Koch, J. *et al.* The bladder cancer m6A landscape is defined by global methylation dilution and focal 3'-UTR hypermethylation. *EMBO Reports* **27**, 2118–2143 (2026).

[10] Sun, H. *et al.* Mild and ultrafast GLORI enables absolute quantification of m6A methylome from low-input samples. *Nature Methods* **22**, 1226–1236 (2025).

[11] Huang, Z. *et al.* Comprehensive profiling of $N^6$-methyladnosine ($m^6A$) readouts reveals novel $m^6A$ readers that regulate human embryonic stem cell differentiation. *Advanced Science* **13**, e10075 (2026).

[12] Hu, L. *et al.* m6A RNA modifications are measured at single-base resolution across the mammalian transcriptome. *Nature Biotechnology* **40**, 1210–1219 (2022).

[13] Huang, S. *et al.* Single-base $m^6A$ epitranscriptomics reveals novel HIV-1 host interaction targets in primary $CD4^+$ T cells. *Journal of Virology* **99**, e01536–25 (2025).

[14] Dai, Q. *et al.* Quantitative sequencing using BID-seq uncovers abundant pseudouridines in mammalian mRNA at base resolution. *Nature Biotechnology* **41**, 344–354 (2023).

[15] Cai, H. *et al.* PUS7 pseudouridylation of 7SK orchestrates human somatic cell reprogramming into iPS cells. *Nature Chemical Biology* (2026).

[16] Zhao, Y. *et al.* Pseudouridylation of 7SK by PUS7 regulates Pol II transcription elongation. *Nature Communications* **16**, 9595 (2025).

[17] Dai, Q. *et al.* Ultrafast bisulfite sequencing detection of 5-methylcytosine in DNA and RNA. *Nature Biotechnology* **42**, 1559–1570 (2024). PMID: 38168991.

[18] Chen, S.-Y. *et al.* Transcriptome-wide RNA 5-methylcytosine profiles of human iPSCs and iPSC-derived cardiomyocytes. *Scientific Data* **11**, 1378 (2024).

[19] Benjamini, Y. & Hochberg, Y. Controlling the false discovery rate: A practical and powerful approach to multiple testing. *Journal of the Royal Statistical Society Series B: Statistical Methodology* **57**, 289–300 (1995).

[20] Herrmann, C. J. *et al.* PolyASite 2.0: a consolidated atlas of polyadenylation sites from 3’ end sequencing. *Nucleic Acids Research* **48**, D174–D179 (2020). PMID: 31617559.

[21] The ENCODE Project Consortium *et al.* Expanded encyclopaedias of DNA elements in the human and mouse genomes. *Nature* **583**, 699–710 (2020).

[22] Luo, Y. *et al.* New developments on the Encyclopedia of DNA Elements (ENCODE) data portal. *Nucleic Acids Research* **48**, D882–D889 (2020).

[23] Roadmap Epigenomics Consortium *et al.* Integrative analysis of 111 reference human epigenomes. *Nature* **518**, 317–330 (2015).

[24] Rozowsky, J. *et al.* The EN-TEx resource of multi-tissue personal epigenomes & variant-impact models. *Cell* **186**, 1493–1511.e40 (2023).

[25] Tierney, J. A. S. *et al.* RiboSeq.Org: an integrated suite of resources for ribosome profiling data analysis and visualization. *Nucleic Acids Research* **53**, D268–D274 (2025).

[26] Luo, Z., Zhang, J., Fei, J. & Ke, S. Deep learning modeling m6A deposition reveals the importance of downstream cis-element sequences. *Nature Communications* **13**, 2720 (2022).
